# A persistent protected state results in an [FeFe]-hydrogenase immune to oxygen

**DOI:** 10.64898/2026.12.23.776325

**Authors:** Feng Zheng, Jifu Duan, Akihiro Kawamoto, Anna Maria Wandinger, Hok Sau Kwong, Julian Kleinhaus, Ulf-Peter Apfel, Silke Leimkühler, Eaazhisai Kandiah, Eckhard Hofmann, Genji Kurisu, Anja Hemschemeier, Thomas Happe

## Abstract

[FeFe]-hydrogenases are highly efficient H_2_-converting biocatalysts, but their catalytic center is rapidly destroyed by O_2_, which remains a major obstacle to their use in practical applications. CbA5H is one of only few characterized [FeFe]-hydrogenases that can resume catalytic activity after exposure to O_2_. It forms an O_2_-protected, albeit catalytically inactive, state by rotating an adjacent cysteine residue towards the catalytic center, thereby blocking access to O_2_. However, CbA5H still loses activity upon O_2_ exposure. We searched for [FeFe]-hydrogenases that might be more O_2_-stable by using sequence signatures from CbA5H. From three candidates, an [FeFe]-hydrogenase from *Paraclostridium bifermentans*, PbHydA, revealed to be very stable both during long-term incubation in air as well as upon several cycles of air-purging and re-activation. Infrared spectroscopy and protein film electrochemistry show that PbHydA has an inherent propensity to form, and remain in, the O_2_-protected state in the absence of reducing conditions. We obtained a cryo-electron microscopy structure of PbHydA in its O_2_-protected state, which revealed it to be highly similar to CbA5H. However, a flexible loop near the active site features a valine instead of an isoleucine as found in CbA5H, and a Val-to-Ile variant was more O_2_-sensitive, suggesting that this position accounts for parts of the difference between CbA5H and PbHydA. In view of the results from previous studies and our findings, we suggest that the flexibility of this region and a hinge-like motion of the involved loops play a major role for adopting and maintaining the O_2_-protected state in CbA5H-type [FeFe]-hydrogenases.

**Significance Statement:** [FeFe]-hydrogenases are molecular hydrogen (H_2_) -converting enzymes essential for nature but also regarded as promising for a sustainable H_2_ economy. Until ten years ago, only enzymes irreversibly destroyed by molecular oxygen (O_2_) were known. A reasonably O_2_-stable [FeFe]-hydrogenase termed CbA5H was discovered in 2016, and it protects itself by conformational changes that prevent O_2_ binding. Here, we studied a highly active CbA5H-like enzyme from *Paraclostridium bifermentans*, PbHydA, which, in contrast to CbA5H is all but immune to O_2_. Our studies, which include the solvation of its structure, suggest that PbHydA features enhanced protein flexibility and different redox properties, resulting in an enzyme that prefers the O_2_-protected state. This enzyme would be amenable to aerobic handling on an industrial scale.

## Introduction

Molecular hydrogen (H_2_), as an energy carrier, is widely regarded as one of the most promising alternatives to fossil fuels (1). Before transitioning to a H_2_-based sustainable society, however, the development of robust, efficient and inexpensive H_2_-converting catalysts remains one of the most important tasks (2). Noble metals such as platinum are highly active H₂-converting catalysts, but their limited natural abundance precludes widespread application. H_2_-converting enzymes of the class of [FeFe]-hydrogenases employ earth-abundant iron in a catalytic center known as the H-cluster instead, and they display catalytic efficiencies comparable to those of noble metals (3, 4) with reported turnover frequencies of up to 16,500 s^-1^ (5). However, in most of the [FeFe]-hydrogenases studied to date the H-cluster is destroyed upon exposure to molecular oxygen (O_2_) (6-9). (10, 11)Identifying and exploiting [FeFe]-hydrogenases that combine good stability, high activity, and low production costs is therefore required for applications on a large scale.

The active site of [FeFe]-hydrogenases, the H-cluster, is composed of a canonical [4Fe-4S] cluster ([4Fe]_H_) and a unique diiron site ([2Fe]_H_). The two iron ions of the [2Fe]_H_ subcluster are referred to as the proximal and distal iron ions (Fe_p_ and Fe_d_), depending on their positions relative to [4Fe]_H_ (10, 11). Under catalytic conditions, [4Fe]_H_, Fe_p_, and Fe_d_ interconvert between the charges of +2 and +1 (12, 13). The low-valent states of Fe_p_ and Fe_d_ are enabled by their coordinating ligands, which are carbon monoxide (CO) and cyanide (CN^−^), whose stretching vibrations are readily probed by infrared (IR) spectroscopy. Because these vibrational frequencies report on the electronic structure of the H-cluster, IR spectroscopy is a commonly applied tool for characterizing catalytic or resting states of the H-cluster (12, 13).

Previously, a few [FeFe]-hydrogenases have been identified that exhibit resistance to O_2_ (14-22). In contrast to the rapid degradation of the H-cluster of “canonical” [FeFe]-hydrogenases that is initiated by O_2_ binding to Fe_d_ (7-9), the active site of these O_2_-stable [FeFe]-hydrogenases can reversibly enter an inactive state termed H_inact_ in which exogenous hydrosulfide (SH^−^) (23-25) or the thiolate of a nearby cysteine residue acts like a safety-cap and binds to Fe_d_ [Winkler 2021, Alogaidia 2026, Duan 2026](17, 19, 26), thereby shielding it against O_2_. The formation of the cysteine-dependent H_inact_ state is an intrinsic property of these enzymes and has been characterized in most detail in the case of CbA5H, an [FeFe]-hydrogenase from *Clostridium beijerinckii* (16-19, 21, 26, 27). A state very similar to H_inact_ can also be found in other [FeFe]-hydrogenases, but its identity remains elusive (28-30). H_inact_ is an over-oxidized H-cluster species in which [4Fe]_H_, Fe_p_, and Fe_d_ all adopt a +2-oxidation state. One-electron reduction of H_inact_ specifically at Fe_d_ reactivates CbA5H to the resting oxidized state (H_ox_), which is suggested to be the entry point of the catalytic cycle (16, 17, 21, 27). Upon this reduction event, the thiolate of the protecting cysteine, C367 in the case of CbA5H, detaches and relocates to about 6 Å away from Fe_d_ (18), where it assumes its catalytic role in shuttling protons between the H-cluster and the protein surface through the proton transfer pathway (PTP) (31-33).

While the presence of a cysteine at this site and its role in proton transfer is conserved among [FeFe]-hydrogenases of the phylogenetic group A (34), the conformational change of C367 between H_inact_ and H_ox_ states of CbA5H is enabled by the flexibility of the loop that carries it (Cys-loop), which is in turn tuned by residues surrounding the loop. Specifically, L364 within the loop and P386 and A561, which sandwich the loop—together termed the LPA motif—are smaller than their counterparts in O₂-sensitive [FeFe]-hydrogenases, which renders the loop more flexible and enables the switch between the H_inact_ and active states (*SI Appendix*, Fig. S1) (17-19, 26). Also residues at the protein surface and in other protein domains were found to influence the kinetics of the transition between H_inact_ and active states (19, 35).

In addition to the catalytically essential domain that hosts the H-cluster (termed H-domain in all [FeFe]-hydrogenases), CbA5H features a soluble-ligand-binding β-grasp (SLBB) domain, a zinc-bound four helix domain (Zn-domain), and a ferredoxin-like domain with two accessory [4Fe4S]-clusters (Fd-domain), arranged from N- to C-terminus (16-18). CbA5H forms an anti-parallel homodimer which is maintained by interactions between the Zn-domain from one protomer and the H-domain from the other. Although a monomeric variant is still O_2_-stable, the dimer has a higher melting temperature and retains more activity after anoxic incubation at room temperature than the monomer (18).

Sequence analyses have revealed numerous CbA5H-like [FeFe]-hydrogenases (18). Yet only few examples of [FeFe]-hydrogenases are known to be O_2_-stable, suggesting that the natural pool of these enzymes remains poorly explored. Moreover, CbA5H still loses a substantial fraction of its activity upon exposure to air (21, 27, 36). Here, we analyzed additional [FeFe]-hydrogenases that we selected based on sequence signatures similar to CbA5H. Thereby, we wanted to test the hypothesis that other enzymes might feature different propensities with regard to forming an O_2_-protected state. Additionally, although the mechanism of O_2_-stability in CbA5H is now relatively well-understood, we aimed at adding additional candidates of O_2_-stable [FeFe]-hydrogenases to broaden the mechanistic knowledge based on individual structural features. From the selected [FeFe]-hydrogenases, PbHydA from *Paraclostridium bifermentans* stood out in that it was noticeably more stable, both with regard to O_2_ exposure and to long-term storage at room temperature, although its overall architecture closely resembles that of CbA5H as demonstrated by its cryo-electron microscopy (cryo-EM) structure. Fourier-transform IR (FTIR) spectroscopy and protein-film electrochemistry (PFE) analyses indicate that PbHydA adopts, and remains in, the O_2_-protected state H_inact_ far more readily than CbA5H. A single valine-to-isoleucine substitution in the Cys-loop results in a less O_2_-stable PbHydA variant, indicating that this position is an important determinant of this difference. Combined with its high turnover activity, the stability of PbHydA makes it a promising candidate for larger-scales applications in that its production, purification and storage do not require the extensive protective measures that would be essential for handling O_2_-sensitive hydrogenases.

## Results

### PbHydA is a Particularly O_2_-Stable [FeFe]-Hydrogenase

Two homologues of CbA5H, namely PbHydA and an [FeFe]-hydrogenase from *Fusobacterium gonidiaformans* (FgHydA) were identified based on a similar protein architecture [*SI Appendix*, Fig. S2] as well as the presence of the LPA-motif [*SI Appendix*, Fig. S3]. These two enzymes could be heterologously produced and purified (see details in the Materials and methods section). To assess their catalytic activities and O_2_ stability relative to CbA5H, sodium dithionite (NaDT) and methyl viologen (MV) -driven H_2_ production assays were performed. Under anoxic conditions, the specific H_2_ production activities of CbA5H, PbHydA, and FgHydA were 2508±309, 1443±167, and 63±20 µmol H_2_ mg^-1^ min^-1^, respectively. In parallel, aliquots of the three enzymes were purged with pure O₂ for 1 h and assayed again. The activity of CbA5H decreased by 66 % (Figure 1a). In contrast, PbHydA and FgHydA retained essentially the same activity as measured without O₂ exposure, suggesting a more pronounced O_2_ stability (Figure 1a). Because of the comparably low activity of FgHydA, we did not analyze this enzyme further.

**Figure 1.**
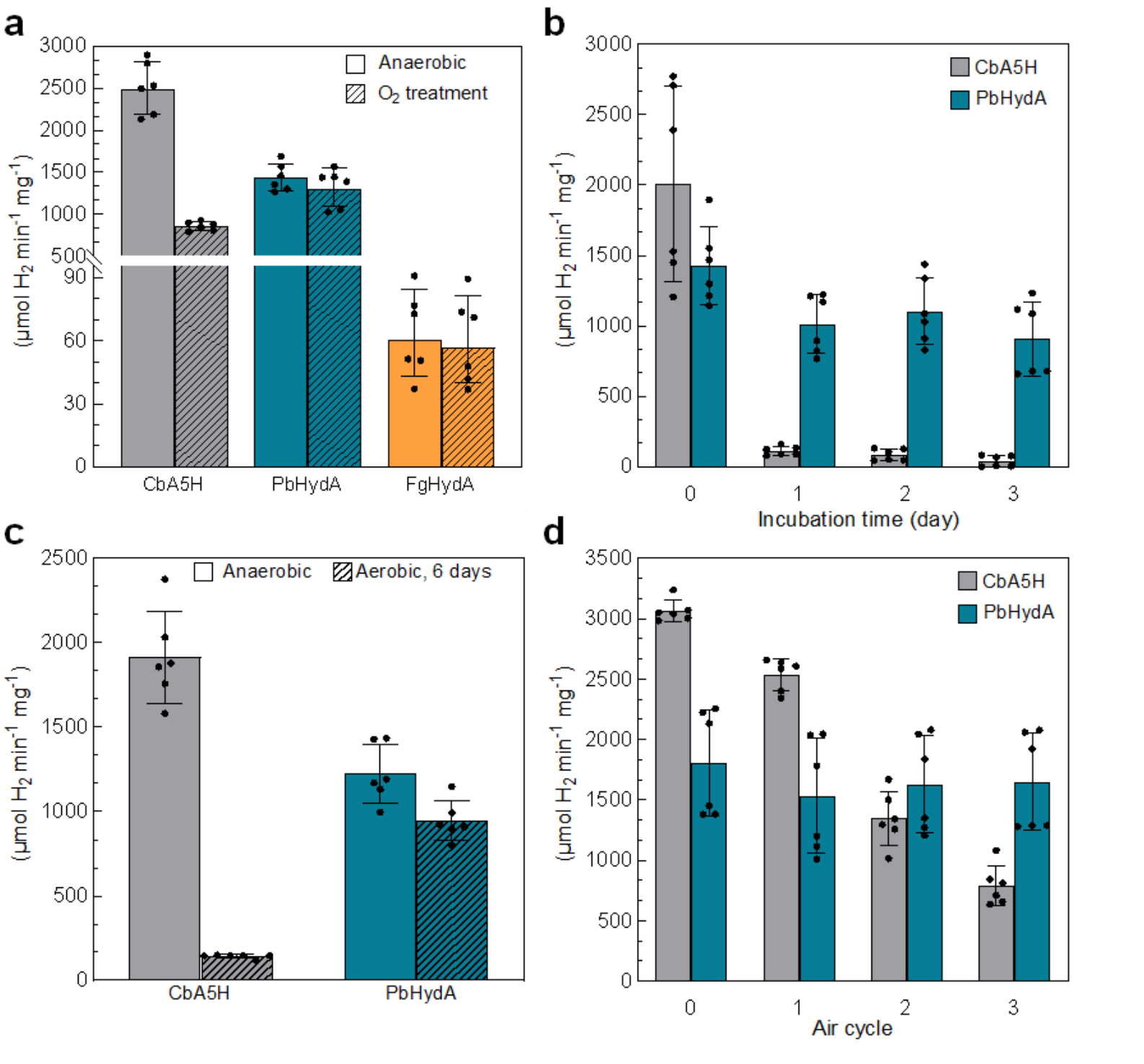
Activity and oxygen stability of the analyzed [FeFe]-hydrogenases. **(a)** H_2_ production activities of CbA5H, PbHydA, and FgHydA were compared under anoxic conditions and after O_2_ exposure. For the latter, proteins at 15 µg/mL were treated with humidified pure O_2_ for 1 h on ice. **(b)** to **(c)** The remaining H_2_ production activities of CbA5H and PbHydA were analyzed after different O_2_ exposure treatments. **(b)** Proteins at concentrations of 20 mg/mL were incubated in air at room temperature for three days. **(c)** Proteins at a more than thousand-fold lower concentration (15 µg/mL) were incubated in air at ∼7 °C for six days. **(d)** Proteins at concentrations of 15 mg/mL were subjected to three consecutive cycles of air exposure for 15 min, each followed by purging with 100 % H_2_ for 20 min under anoxic conditions. **(a)** to **(d)** In all cases, H_2_ production activity was measured after exposing the enzymes briefly to the anoxic atmosphere in the anoxic glove box that also contains about 2 % of H_2_, using an assay mixture containing 100 mM sodium dithionite, 10 mM methyl viologen and 400 ng protein in 0.1 M K_2_HPO_4_/KH_2_PO_4_ buffer, pH 6.8. After purging the reaction mixtures with argon for 5 min, they were incubated at 37 °C for 20 min, followed by H_2_ quantification using gas chromatography. During O_2_/air treatment, the residual dithionite concentrations were comparable between CbA5H and PbHydA, at approximately 1 µM in experiments shown in panel **a** and **c**, and 1 mM in the assays shown in panels **b** and **d**. All experiments were done in technical triplicates with two independently produced protein batches.

For practical biotechnological applications of enzymes, stability on the order of days is important. We therefore compared the H_2_ production activities of CbA5H and PbHydA after several days of incubation in air at room temperature (approximately 25 °C). CbA5H had lost about 94 % of its activity already after one day, and the remaining activity dropped to about 2 % after two additional days (Figure 1b). PbHydA, instead, kept about 64 to 77 % of its original activity for three days (Figure 1b). In order to roughly distinguish between mere protein stability effects and O_2_-sensitivity, we repeated this experiment, but incubated the enzymes in air at 7 °C. Under this condition, PbHydA showed no significant loss of activity over the seven days tested (*SI Appendix*, Fig. S4). CbA5H also retained higher activities than in air exposure at 25 °C, but it still lost about 45 % of its activity after one day, and retained only about 26 % of H_2_ producing activity after the 7-day incubation period (*SI Appendix*, Fig. S4). We additionally aimed to test effects of protein concentration, since high concentrations might offer some shielding against O_2_ diffusion. Both CbA5H and PbHydA were diluted to concentrations of 15 µg/ml and incubated in air at 7 °C for six days. Afterwards, CbA5H had lost more than 90 % of its H_2_-evolving activity, whereas PbHydA retained about 77 % activity (Figure 1c). Practical use would also require stability under repeated cycling between anoxic and oxic conditions. To test this property, CbA5H and PbHydA were subjected to repeated cycles of air exposure followed by purging with H_2_, which is known to reactivate CbA5H (16, 17), and H₂ production activity was determined after each reactivation step. The activity of CbA5H decreased by about 17 % after the first cycle, and after the third inactivation–reactivation cycle, only about 26 % of its activity remained (Figure 1d), very similar to what was observed before (35). In contrast, the activity of PbHydA remained almost unchanged over the same three cycles (Figure 1d). These results show that PbHydA is markedly more stable and O₂-resistant than CbA5H. Given its overall very similar primary structure and 76 % sequence identity with regard to CbA5H (*SI Appendix*, Fig. S3), we assumed that PbHydA protects its H-cluster through a similar mechanism and would adopt the H_inact_ state. Since this state has a very distinctive FTIR signature (16, 17, 21), we employed attenuated total reflection Fourier transform infrared (ATR-FTIR) spectroscopy to test this hypothesis.

### PbHydA Adopts the O_2_ Protected State H_inact_ More Readily Than CbA5H

As explained in the introduction, FTIR spectroscopy is sensitive to the stretching modes of the CO- and CN^-^-ligands of the diiron site of the catalytic site of [FeFe]-hydrogenases and is used routinely to study the electronic states of the H-cluster, several of which feature specific signatures (12, 13). CbA5H was studied by Infrared spectroscopy before (16, 17, 21), and we obtained very similar results here (Figure 2a). Under an atmosphere of pure nitrogen (N_2_), CbA5H displayed a dominant H_ox_ state, identified by peaks at 1964, 1940, and 1799 cm^-1^, together with a substantial contribution from the one-electron reduced H_red_H^+^ state, identified by the peak at 1983 cm^-1^. Upon replacing N_2_ with H_2_, the H_red_H^+^ state remained largely unchanged, whereas most of the H_ox_ state converted to the two-electron reduced H_hyd_ state, identified by peaks at 1979, 1963, and 1855 cm^-1^ (37-40). When the atmosphere was exchanged by air, a very pure H_inact_ state was obtained, with signature peaks at 2010, 1992, and 1840 cm^-1^ (16, 17, 21) (Figure 2a).

**Figure 2.**
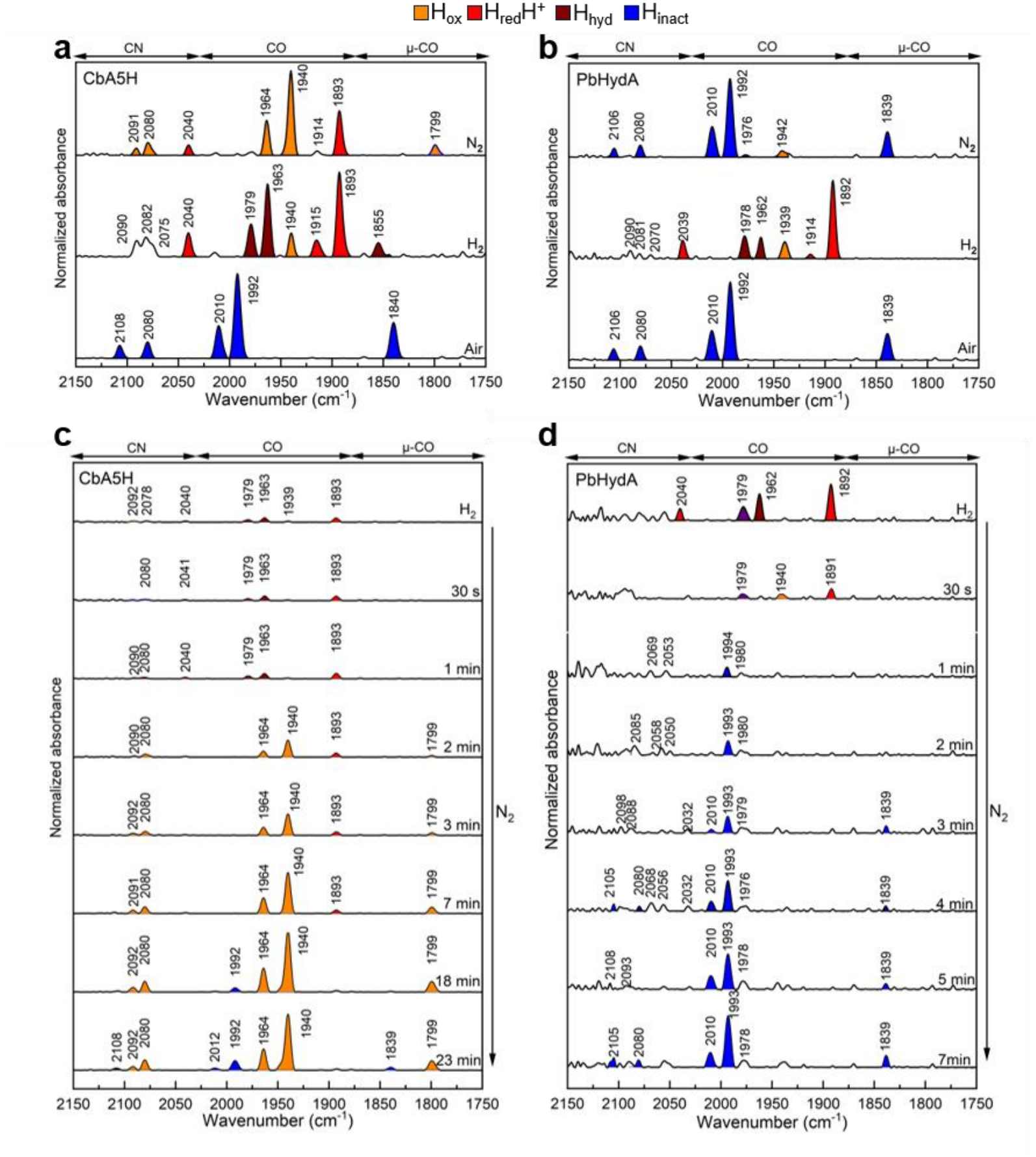
ATR-FTIR spectra of CbA5H and PbHydA in different atmospheres. Steady-state ATR-FTIR spectra of CbA5H (**a**) and PbHydA (**b**) were recorded in an N_2_ atmosphere, followed by purging with H_2_ and then air as indicated in the individual traces. Spectra were recorded after purging with each gas for approximately 15 min. For a better comparison, the spectra obtained with both enzymes were normalized to the same intensities of the most intense peak in each spectrum. **(c)** and **(d)** show time-dependent changes of the H-cluster signals of CbA5H **(c)** and PbHydA **(d)** upon switching the atmosphere from H_2_ to N_2_. The protein films were first partially dried to increase the intensity of the peaks to a level suitable for spectroscopic analysis. Both proteins were then treated with humidified H_2_ for 10 min to establish reduced states before switching to N_2_. Notably, for effective interaction of the protein film with N_2_, the films were kept relatively humidified in the early phase of N_2_ treatment, so that the spectral intensities were not strong. All spectra in **(c)** and **(d)** were normalized to the same intensity of the amide I band. Peaks assigned to H_inact_, H_ox_, H_red_H^+^, and H_hyd_ states are colored blue, orange, red, and brown, respectively. All experiments were done with two individual protein batches in each case, and representative traces are shown.

In contrast to CbA5H, PbHydA exhibited a nearly pure state almost identical to the H_inact_ state of CbA5H under an N_2_ atmosphere (Figure 2b). After the atmosphere was switched from N_2_ to H_2_, this state was replaced by a mixture of peaks corresponding to H_red_H^+^ and H_hyd_, closely resembling the pattern observed for CbA5H, although with different contributions of the individual states. Upon subsequent exposure to air, PbHydA reverted to the pure state observed under N_2_ (Figure 2b). Given the close similarity of this state to the H_inact_ state of CbA5H and its accumulation under air, we assign it as H_inact_ state.

To further resolve the spectral difference between CbA5H and PbHydA under an N_2_ atmosphere, H_2_ was first used to populate comparable fractions of reduced states, namely H_hyd_ and H_red_H^+^. Spectra were then recorded after different periods of time after a change of the atmosphere to N_2_. CbA5H adopted mostly the H_ox_ state, with a small but significant contribution from H_red_H^+^ state, after 2 min under an N_2_ flow, and a very minor fraction of H_inact_ state appeared after 18 min (Figure 2c). In the case of PbHydA, a peak at 1994 cm^-1^, characteristic of the H_inact_ state, was the most intense peak already after 1 min of purging with N_2_, and H_inact_ became the dominant state after 4 min (Figure 2d).

Based on Nernstian principles for proton-coupled electron transfer (PCET) in metalloenzymes, a decrease in pH can result in more positive redox potentials (41, 42), which may thermodynamically favour the oxidative transition from the catalytically competent state H_ox_ to the inactive state H_inact_. We therefore compared FTIR spectra of CbA5H and PbHydA, routinely recorded here at pH 8, in an N_2_ atmosphere at different pH values (*SI Appendix*, Fig. S5). In the case of CbA5H, spectra very similar to those shown in Figure 2a were observed at pH 8 and pH 9. At pH 7, a mixture of H_inact_ and H_ox_ with a ratio of about 60 % to 40 % constituted the spectrum, whereas a pure H_inact_ state was populated at pH 6. This pH-dependent accumulation of H_inact_ agrees with previous FTIR analyses of CbA5H (27). In contrast, in the case of PbHydA, the H_inact_ state dominated at all tested pH values, with only minor contributions of signatures of H_ox_ and additional reduced species detectable at pH 8 and pH 9 (*SI Appendix*, Fig. S5). Collectively, these results indicate that PbHydA exhibits a greater tendency than CbA5H towards accumulating the O_2_-protected state H_inact_.

### C368 and the LPA motif are required for the O_2_ stability of PbHydA

To probe for possible differences between CbA5H and PbHydA we first tested whether the elements known to be important for CbA5H to adopt the O_2_-protected state H_inact_ are similarly important for PbHydA. As summarized in the introduction, cysteine C367, forming the safety-cap, and the LPA motif (L364, P386, and A561) are key to O_2_ stability of CbA5H (17). To test whether the corresponding residues in PbHydA play the same roles, four variants were prepared (*SI Appendix*, Table S1): C368D, in which the safety-cap cysteine is replaced by aspartate, and L365F, P387L, and A564F, in which the small residues of the LPA motif are replaced by the bulkier residues found at the equivalent positions in CpI (17), a well-studied O₂-sensitive [FeFe]-hydrogenase from *Clostridium pasteurianum* (10). Consistent with what was shown for equivalent variants of CbA5H (17), these PbHydA variants also lost most of their H-cluster signals in ATR-FTIR spectra (*SI Appendix*, Fig. S6) after air exposure. This suggests that the basic requirements for an ability to adopt the O_2_-protected state are similar between PbHydA and CbA5H.

### Re-activation of PbHydA requires a low redox potential

The observations that, in contrast to CbA5H, PbHydA readily adopts the H_inact_ state in an N_2_ atmosphere, i.e. simply in the absence of reducing H_2_ (Figure 2), and that CbA5H can be forced to act similarly at a low pH value (*SI Appendix*, Fig. S5) suggest that redox chemistry is involved in the different behavior of PbHydA. To test this, we employed protein film electrochemistry (PFE). In PFE, the enzyme is immobilized on an electrode, so its catalytic activity in terms of current can be followed, while the applied potential is precisely controlled over the full range of driving forces for both H₂ oxidation and H₂ production (43). First, cyclic voltammograms (CV), in which the current is recorded as the applied potential is swept continuously, were recorded. On the oxidative scan, both CbA5H and PbHydA enzymes reached their maximum H₂ oxidation current at approximately −0.3 V vs SHE (standard hydrogen electrode; note that all potentials indicated in this study refer to SHE) (Figure 3a, b), suggesting that CbA5H and PbHydA both formed H_inact_ at a potential of about −0.3 V. During the backward scan, i.e. back towards lower potentials, CbA5H started to generate a positive current at approximately −0.1 V, very likely reflecting reactivation of the enzyme. In contrast, PbHydA showed only minor resumption of oxidative current at −0.25 V, followed by strong resumption of negative current at even lower potentials (Figure 3a, b).

**Figure 3.**
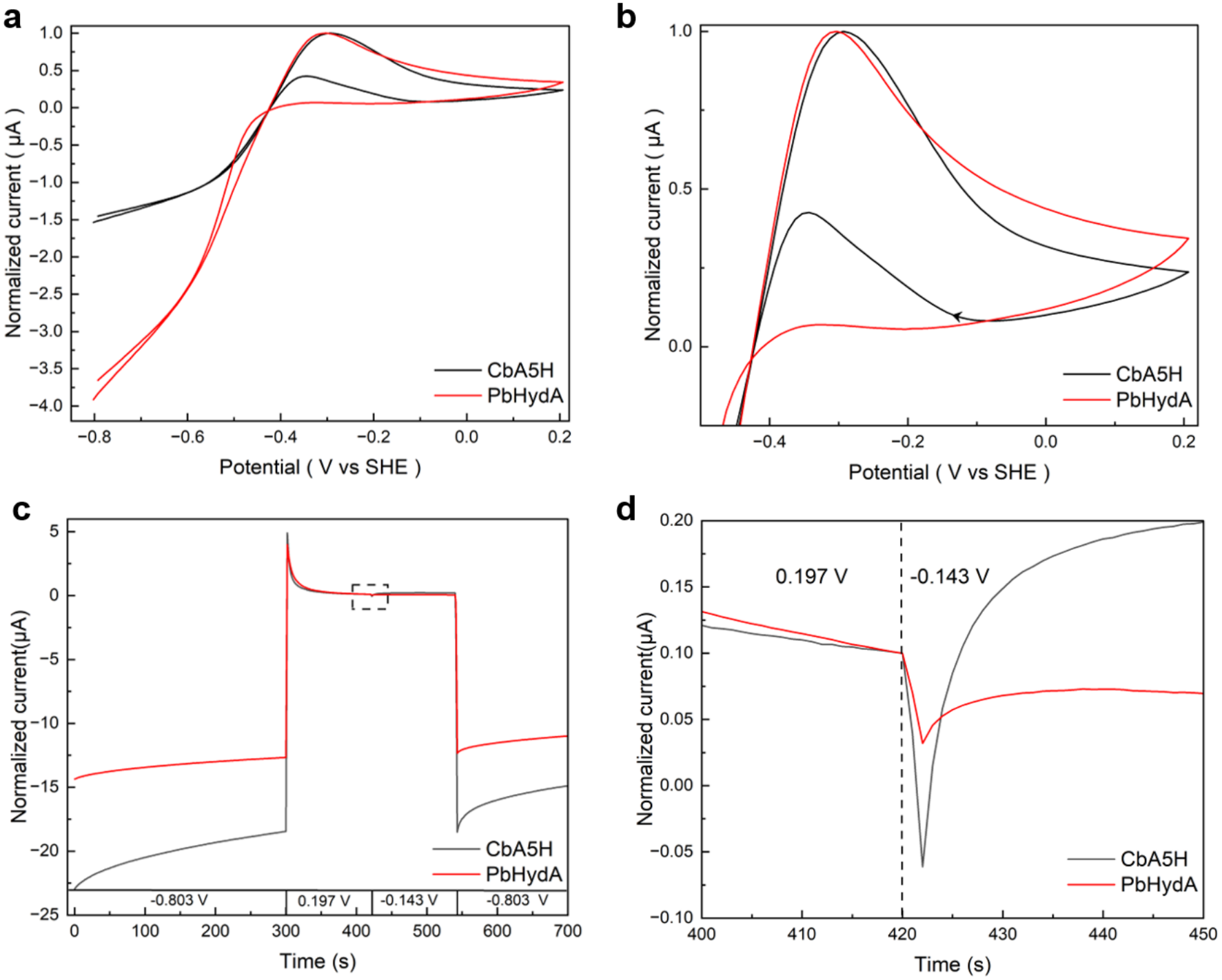
Electrochemical characterization of CbA5H and PbHydA. **(a)** Cyclic voltammograms of CbA5H (black traces) and PbHydA (red traces). Currents were normalized to 1 at −0.3 V and −0.2925 V for PbHydA and CbA5H, respectively. The scan rate was 10 mV s^-1^. **(b)** Enlarged view of the H_2_ oxidation region from panel **(a)**. The arrowhead indicates the onset of reactivation of CbA5H. **(c)** Chronoamperometric measurements of PbHydA and CbA5H were performed by applying the following potentials at the indicated time frames: −0.803 V for 0−300 s, 0.197 V for 301−420 s, −0.143 V for 421−540 s, and −0.803 V for 541−700 s. The currents at t = 420 s served as the reference for normalization. **(d)** Magnified view of panel (**c**) from 400 to 450 s. Measurements were performed under anoxic conditions in mixed buffer (pH7.0) upon purging with H_2_ at 10 L/min, with an electrode rotation rate of 3000 rpm and at 10 °C. All PFE experiments were done with two individual protein batches of both CbA5H and PbHydA, and representative traces are shown.

To further support this 150 mV-difference of the reactivation potentials of CbA5H and PbHydA, another PFE method, multi-step amperometry (MSA) was used. In MSA, the current is recorded as the applied potential is stepped between predefined values (43). The potential was first held at −0.803 V to drive H_2_ production in step 1 (Figure 3c, d). For both enzymes, the current decreased slightly over time, which is typical for film loss for enzymes that are not covalently immobilized on the electrode (Figure 3c). After 300 s, the potential was raised to 0.197 V, high enough to inactivate both enzymes according to the results of the CV scans (Figure 3a, b), and held there for 120 s during which hardly any currents could be measured, as expected (Figure 3c, d). The potential was then lowered to −0.143 V, a value lying between the reactivation onsets of the two enzymes as determined by CV (−0.1 V for CbA5H and −0.25 V for PbHydA), at which CbA5H, but not PbHydA, should reactivate. As anticipated from the CV data and apart from a brief transient caused by the potential change, the current of CbA5H increased during this step, whereas that of PbHydA remained essentially unchanged, supporting the observation made during CV scans that PbHydA requires a lower redox potential to be reactivated (Figure 3d). A final potential change back to −0.803 V restored the currents of both CbA5H and PbHydA (Figure 3c), showing that the enzymes were not irreversibly damaged by the proceedings.

### The Cryo-EM Structure of PbHydA in H_inact_ State Reveals an Overall Similarity to CbA5H

To form structure-based hypotheses about how PbHydA achieves its higher O_2_ stability, we determined its structure by cryo-electron microscopy (cryo-EM). The structure was determined at a resolution of 2.24 Å (*SI Appendix*, Fig. S7 and Table S2) and revealed PbHydA to be homodimeric and to be in the H_inact_ state (see below). The latter was expected because samples had been prepared under oxic conditions. The overall architecture closely resembles that of the X-ray structures of CbA5H in the H_inact_ state (18, 19, 26), with a root mean square deviation of 1.14 Å over 1,100 superposed Cα atoms from both protomers, indicating that the global fold and the relative arrangement of the two protomers are well conserved, which is supported by an overlay of CbA5H and PbHydA (Figure 4). As predicted from the sequence similarity between these two [FeFe]-hydrogenases, the structure of PbHydA comprises the same domain arrangement as CbA5H, with SLBB-, Zn-, Fd- and H-domain from the N- to the C-terminus (Figure 4a). The presence of Zn and Fe ions in PbHydA was additionally confirmed by inductively coupled plasma-optical emission spectrometry (ICP-OES) (*SI Appendix*, Fig. S8). The architecture of the residues forming the PTP in other [FeFe]-hydrogenases is conserved and also very similar to that of CbA5H (*SI Appendix*, Fig. S9) (17, 31-33).

**Figure 4.**
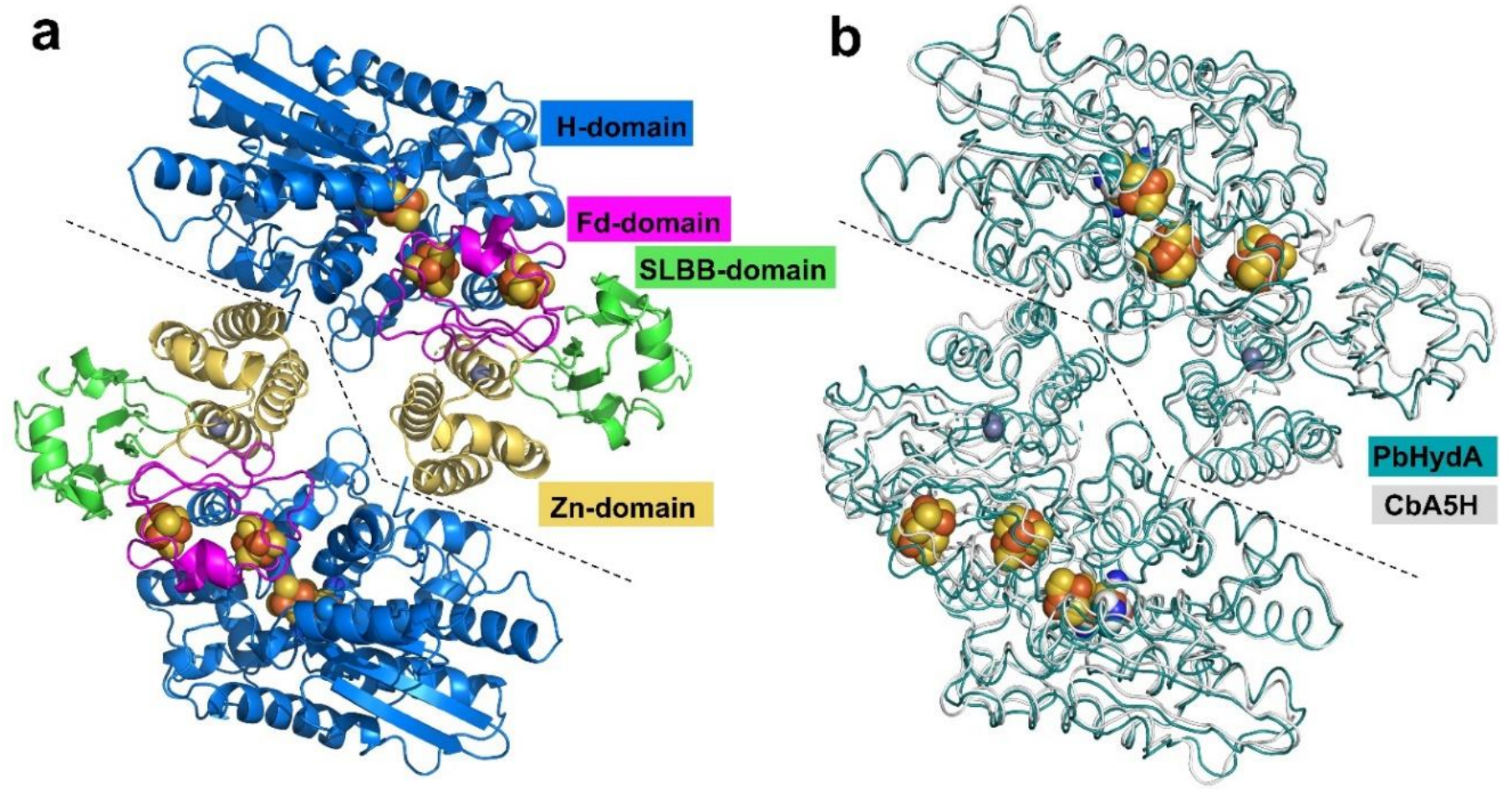
Cryo-EM structure of PbHydA and its superposition with CbA5H. **(a)** The homodimeric structure of PbHydA in the H_inact_ state (PDB 52CO). Each protomer is divided into four domains from the N terminus to the C terminus as shown in CbA5H, the SLBB-, zinc-binding four helix- (Zn-), ferredoxin-like- (Fd-), and H-domains (18), which are colored green, yellow, magenta, and dark blue. **(b)** The homodimeric CbA5H (PDB 9RKM; backbone colored in gray) (19) in the inactive state was superimposed onto PbHydA characterized here (PDB 52CO; backbone colored in dark teal). **(a)** and **(b)**: Dashed lines indicate separation between the two protomers; inorganic clusters and zinc ions are shown as spheres.

We then examined the H-cluster and Cys-loop regions in more detail. The map quality was good, as judged by the clear density for the H-cluster, as well as the residues forming the Cys-loop and the LPA motif (Figure 5). The conformations of these structural elements match those of CbA5H in the H_inact_ state very closely (17-19, 26), supporting the assignment of the H_inact_ state to the structure of PbHydA. However, we noted that Ile-372 of CbA5H is replaced by a valine (Val373) in PbHydA (Figure 5). This position lies close to the Cys-loop, and the change in side-chain volume may affect the loop dynamics during the transition between H_inact_ and active states. Therefore, it may contribute to the different O_2_ stability of the two enzymes.

**Figure 5.**
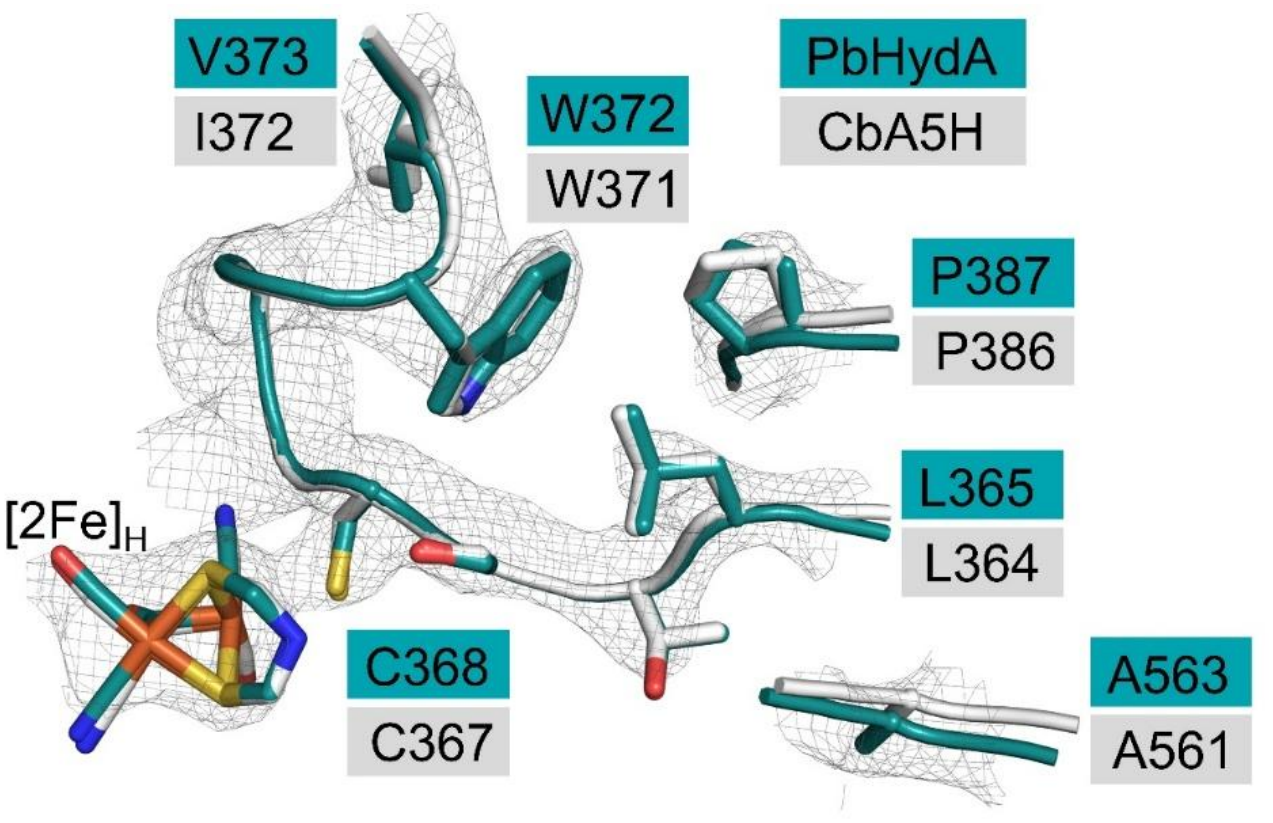
Comparison of residues forming the Cys-loop and the LPA motif in CbA5H and PbHydA. The structure of CbA5H in its H_inact_ state (PDB 30JK; carbon atoms colored in white) (26) was superimposed onto the structure of PbHydA (PDB 52CO; carbon atoms colored in deep teal). The electron density map (EMDB 101283) was contoured at 10 σ for the depicted residues and [2Fe]_H_ of PbHydA.

### V373 of PbHydA contributes to its enhanced O_2_ stability

To test this hypothesis, variants PbHydA-V373I and CbA5H-I372V were generated and their O_2_-stability was compared both by hydrogenase activity assays and during chronoamperometric PFE analyses (Figure 6). Under anoxic conditions, both variants showed H_2_ production activities comparable to those of the corresponding wild type enzymes, with variations below 25 % (Figure 6a, b). After 1 h of exposure to pure O_2_ at low protein concentrations, PbHydA retained its activity, whereas CbA5H kept only 32 % of its original activity. In contrast, CbA5H-I372V had lost only 50 % of hydrogenase activity after O_2_ exposure, whereas PbHydA-V373I, in contrast to its wildtype form, kept only 72 % of the catalytic activity of the anoxically incubated enzyme (Figure 6a, b). These results suggested that an isoleucine at this position is less favorable to O_2_ stability than a valine.

**Figure 6.**
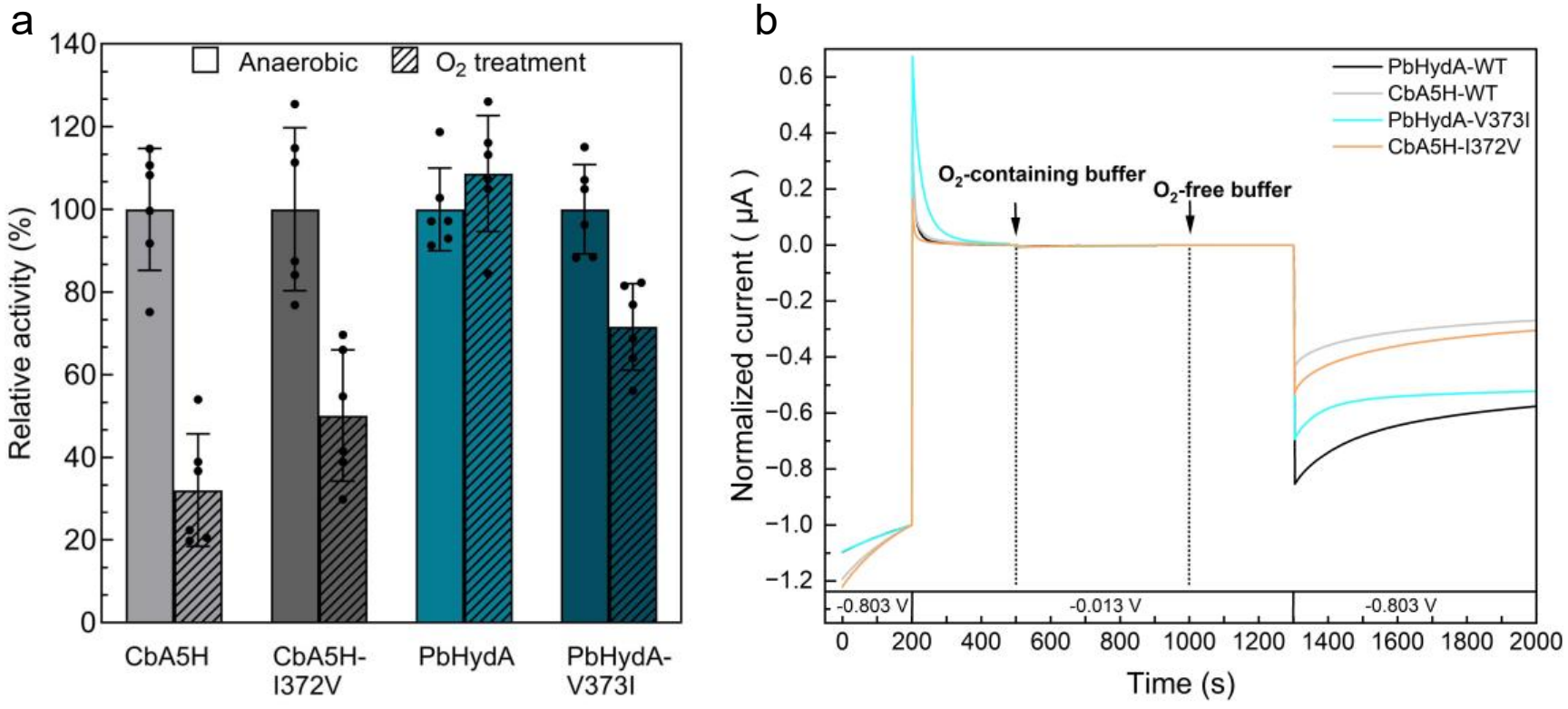
O_2_-stability of CbA5H and PbHydA probed by H_2_ production assays and PFE. **(a)** Relative H_2_ production activities of CbA5H, CbA5H-I372V, PbHydA, and PbHydA-V373I under anoxic conditions and after O_2_ exposure were determined. The shown activities were each calculated relative to the activities determined from solely anoxically incubated enzymes, which were set to 100 %. Absolute activities are shown in Figure S10. For O_2_ exposure, proteins at concentrations of 15 µg/mL were purged with humidified pure O_2_ for 1 h at room temperature. Hydrogenase activity was analyzed by a sodium dithionite- and methyl violgen-driven assay in in 0.1 M K_2_HPO_4_/KH_2_PO_4_ buffer, pH 6.8, as described in the caption of Figure 1. (b) Chronoamperometric analyses of PbHydA, PbHydA-V373I, CbA5H, and CbA5H-I372V were performed to test their O_2_-stability in an enforced inactive state. The following potentials were applied at the indicated time intervals: −0.803 V for 0−200 s, −0.013 V for 201−1300 s, and −0.803 V for 1300−2000 s. Measurements were conducted at pH 7.0 and 10 °C with a rotation speed of 3000 rpm under 100% H_2_. After 500 s, the buffer was removed and an equal volume of O_2_-saturated buffer was injected into the cell. After 1010 s, the O_2_-containing buffer in the cell was removed and exchanged with same volume of O_2_-free buffer. The removal and exchange with O_2_-free buffer was repeated five times to minimize the residual O_2_ concentration in the cell. All experiments were done with biological duplicates, and the hydrogenase activity assays in technical triplicate. In panel **(b)**, representative traces are shown.

To corroborate this observation with an additional method, protein-film electrochemistry in the MSA mode was applied (Figure 6b). The potential was first held at −0.803 V to drive H₂ production, and the currents were normalized to the values recorded at 200 s. The potential was then stepped to −0.013 V upon which the currents transiently became positive because of the large potential change, but then dropped to zero, which, as noted above, indicates inactivation of the enzymes and the formation of H_inact_, respectively. After 500 s, buffer saturated with pure O_2_ was injected into the electrochemical cell, and the enzymes on the electrode were incubated in this buffer for 500 s. The buffer was then exchanged five times with anoxic buffer to remove O₂ from the cell, and the potential was returned to −0.803 V to induce H₂ production activity and analyze whether activity was lost after O_2_ exposure. Wild type CbA5H had indeed lost about 60 % of its activity as judged by the current determined at t = 1300 s and compared to the original currents at t = 200 s (Figure 6b). Note that this is in contrast to the complete retention of CbA5H activity reported in our previous study, in which, however, a much lower O_2_ concentration was applied (17). According to the currents at t = 1300 s the CbA5H-I372V variant had lost about 45 % of its activity. The PbHydA wild type enzyme also showed a moderately lower activity after this treatment and recovered about 85 % of the original current, whereas the PbHydA-V373I variant retained about 70 % of its initial activity determined at 200 s (Figure 6b). Note that we did not include film loss in our calculations.

## Discussion

[FeFe]-hydrogenases have long been of interest for both basic and applied research, as H_2_ cycling is an important facet of mostly hypoxic ecological niches (44), and the high efficiency of this type of hydrogenases might be of value in a sustainable H_2_ economy (45). Until ten years ago, their pronounced O_2_ sensitivity was assumed to be an inherent feature of [FeFe]-hydrogenases that are mostly found in strict anaerobes (46), and the discovery of CbA5H, which can adopt the O_2_-protected state H_inact_, opened up new directions in research and application in the hydrogenase field (16). Since then, additional O_2_-stable [FeFe]-hydrogenases have been discovered (20, 22), opening up comparative studies. Notably, these newly discovered [FeFe]-hydrogenases mostly show differences with regard to CbA5H, and among each other, which might help to understand the mechanism(s) that evolved in these enzymes in detail.

Here, we identified and characterized PbHydA, an [FeFe]-hydrogenase from *P. bifermentans*, which shares 76 % sequence identity with CbA5H and the same domain architecture as initially indicated by its primary structure (*SI Appendix*, Fig.S2 and S3), and confirmed by the cryo-EM structure of PbHydA (Figures 4 and 5; *SI Appendix*, Fig.S9). However, in contrast to CbA5H, which loses activity upon prolonged or repeated exposure to O_2_ (21, 35, 36), suggesting that its O_2_-protected state is somewhat ‘leaky’, PbHydA was very stable and hardly lost activity under all conditions employed for O_2_ exposure that we tested (Figures 1 and 6; *SI Appendix*, Fig.S4). It should be noted that the H_2_-producing activity of PbHydA was particularly more resistant to previous O_2_ exposure than that of CbA5H when both enzymes were incubated at room temperature, whereas the difference was not that pronounced upon incubation at 7 °C (compare Figure 1 and *SI Appendix*, Fig. S4). This suggests that a part of the difference is due to a generally higher protein stability of PbHydA.

However, our analyses reveal additional differences between CbA5H and PbHydA that very likely account for the latter’s pronounced O_2_-resistance, and that indicate a – perhaps only moderately – different mechanism of adopting the O_2_-protected state. Employing ATR-FTIR, it was obvious that PbHydA readily assumed the H_inact_ state upon exposure to N_2_ gas, whereas CbA5H accumulated active redox states of the H-cluster in N_2_ at pH 8 and only showed small contributions of H_inact_ after almost 20 min of N_2_ purging (Figure 2). As has been noted before (27), and as we could reproduce here, this behavior of CbA5H is pH-dependent, and H_inact_ accumulated in this enzyme in an N_2_ atmosphere at pH 7 and 6 (*SI Appendix*, Fig. S5). Notably, however, PbHydA revealed to be almost completely in the H_inact_ state at pH 8 (*SI Appendix*, Fig. S5), confirming its propensity to adopt the O_2_-protected state. As already mentioned in the results section, evidence points to [FeFe]-hydrogenases employing proton-coupled electron transfer (42), which connects redox potentials and pH (41). Indeed, PFE experiments indicated that PbHydA, after being rendered inactive by applying a high potential, required a lower redox potential to resume its catalytic activity (Figure 3). This behavior was reminiscent of an O_2_-stable [FeFe]-hydrogenase from *Terrisporobacter glycolicus*, termed TgHydA1, that requires strong reductants to even partially accumulate active H-cluster states, and whose reactivation kinetics are much slower than those of CbA5H (20). However, in view of the data available, the O_2_-protective mechanism of TgHydA appears different from that of PbHydA in that the oxidative current of TgHydA was inactivated during PFE experiments at lower redox potentials than CbA5H (20), whereas here, CbA5H and PbHydA showed the onset of inactivation at the same redox potential (Figure 3). Additionally, TgHydA revealed a hydrogenase activity about ten-fold lower than PbHydA, suggesting that catalytic features of this enzyme are different (20). We also noted commonalities and differences between PbHydA and the group B [FeFe]-hydrogenase from *Thermosediminibacter oceani*, ToHydA, which we characterized recently. ToHydA, like PbHydA, formed the H_inact_ state already in N_2_ at pH 8 and was more O_2_-stable than CbA5H under prolonged incubation in air (22). In ToHydA, the Cys-loop contains an additional cysteine, which is required for full O_2_ stability, and which was suggested to contribute to the flexibility of the loop and thereby facilitating the formation of the H_inact_ state (22).

Current data, both from literature and those shown here, cannot yet fully explain the differences in O_2_ stability observed in the mentioned [FeFe]-hydrogenases, however, the data we show here support previous results and hypotheses that the dynamics of protein movements play a major role. It appears that all of the candidates examined to date employ the proton-transporting cysteine residue near the open coordination site of the H-cluster to ‘moonlight’ as a safety-cap, and a flexible loop region to allow its conformational change (17, 20, 22). For PbHydA, the relevance of the known participating residues was revealed here by the structural conservation of the corresponding regions (Figure 5) and by the O_2_ sensitivity of variants of this cysteine residue as well as of the residues of the LPA motif (*SI Appendix*, Fig. S6). However, a rather minor difference in the Cys-loop, namely a valine (V373) in PbHydA and an isoleucine at the corresponding position of CbA5H (I372) appears to contribute to the different O_2_ stability observed for these two enzymes, as reciprocal exchanges resulted in enzymes with likewise reciprocally changed O_2_ stability (decreased in PbHydA-V373I and increased CbA5H-I372V). Notably, TgHydA also contains a Val at the corresponding position (20). Because of the different behavior of TgHydA, both with regard to its activity and its persistent H_inact_ state, PbHydA and TgHydA cannot be compared directly, but it is well possible that this Val also plays a role for the stability observed for TgHydA (20). It is also noteworthy that CbA5H-M382, whose exchange resulted in a more O_2_-stable CbA5H variant and higher protein flexibility as calculated by molecular dynamics simulations (35) is connected with the same helix as CbA5H-I372, and, by structural homology, PbHydA-V373.

Mechanistically, a hinge-like model for in- and re-activation of O_2_-stable [FeFe]-hydrogenases might be suggested. From the structures of CbA5H in its active and inactive states, it is clear that the Cys-loop undergoes a coordinated conformational change between the two states, whereas the region around C368 that binds the [4Fe]_H_ subcluster remains relatively stationary (Figure 7a), so that it can be regarded to act as a hypothetical pivot (Figure 7a). In CbA5H in its inactive state, Ile372 forms two short van der Waals contacts with Tyr637, approximately 3.5 and 3.7 Å in length, that cannot be observed for Val373 in PbHydA (Figure 7b). The loss of these contacts upon replacement of isoleucine by the smaller valine is expected to alter local steric packing and the conformational energetics of the loop. We therefore suggest that this residue functions as an indirect packing-based modulator of the proposed hinge motion, providing a possible structural explanation for the pronounced spectroscopic and electrochemical differences between CbA5H and PbHydA. Of course, since the present structures represent static states, this model remains to be tested in dynamic fashions, and additional substitutions at other positions of this loop will help to support or reject this hypothesis.

**Figure 7.**
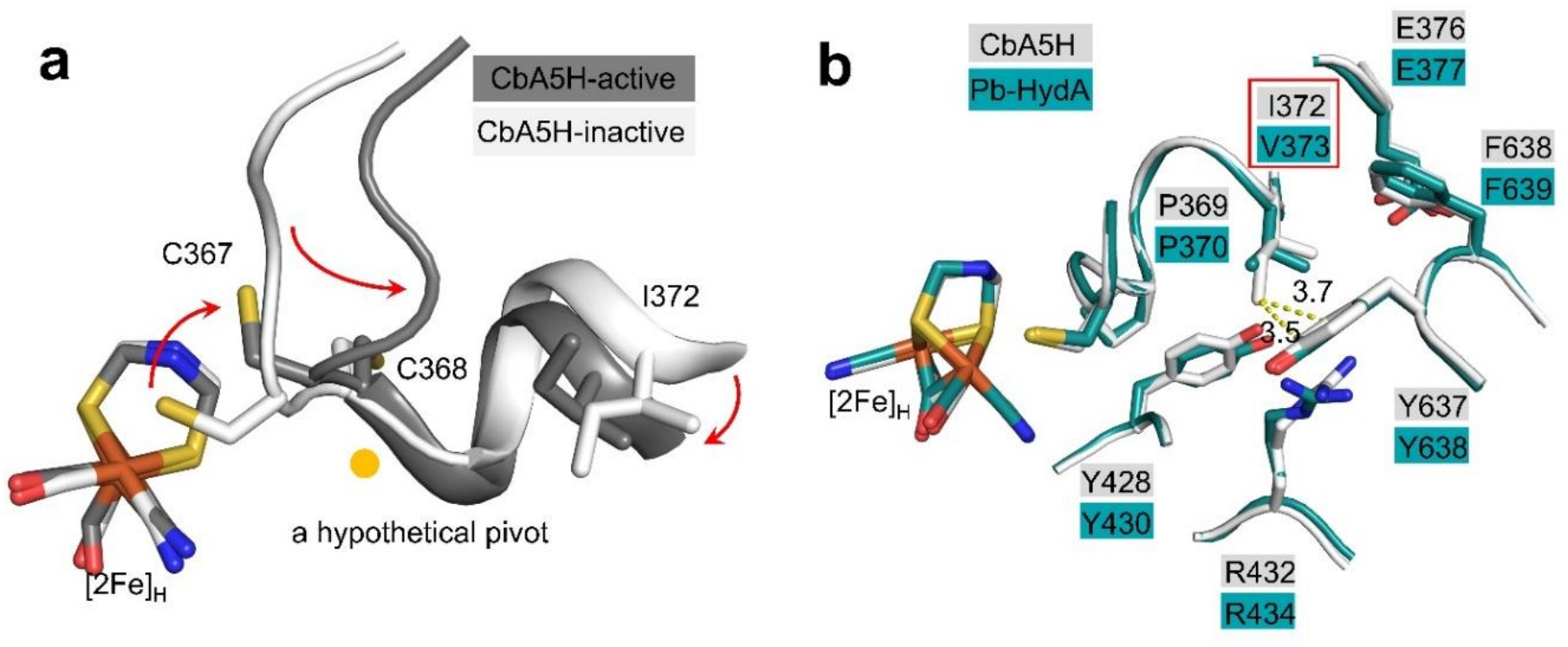
A Proposed hinge-like activation mechanism of O_2_-stable [FeFe]-hydrogenases employing the Cys-based safety-cap mechanism. (**a**) Superimposition of the inactive (white) and active (gray) states of CbA5H shows the motion of the Cys-loop in a hinge-like manner. In this model, the relatively rigid region of the [4Fe]_H_-subcluster binding cysteine next to the safety cap cysteine (C367 in CbA5H; C368 in PbHydA) acts as a structural pivot indicated as a yellow circle, while the two ends of the loop and helix undergo coupled conformational changes (red arrows) that drive the reversible detachment of Cys367 from the [2Fe]_H_ subcluster. (**b**) Local comparison of inactive-state structures of CbA5H (white) and PbHydA (dark teal). The short van der Waals contacts (3.5 Å, 3.7 Å) between Ile372 and the aromatic ring of Tyr637 in CbA5H are shown as yellow dashed lines, but they are absent in PbHydA, likely due to the smaller size of the corresponding Val373. The position of PbHydA-V373/CbA5H-I372 is indicated by a red frame.

## Materials and Methods

### Protein sequences

The protein sequences for PbHydA and the [FeFe]-hydrogenase from *Fusobacterium gonidiaformans* (FgHydA) were retrieved from the HydDB database (https://hyddb.net/browser/) (47) with NCBI accession numbers WP_021433568.1 (PbHydA) and WP_010680041.1 (FgHydA). The corresponding coding sequences were codon-optimized for *Escherichia coli* strain K12 and synthesized by Biocat GmbH (www.biocat.com) and Thermo Fisher Scientific (www.thermofisher.com). Sequences coding for a spacer (DIWSVGVKLFGGGSGGGSGG) followed by a Strep-tagII sequence (WSHPQFEK) were added to the 3’-end of each coding sequence to equip the recombinant proteins with a C-terminal Strep-tagII. All DNA sequences were integrated into the pET21b vector under the control of a T7 promotor. QuikChange PCR was performed to generate the expression constructs for PbHydA protein variants using Q5 High-Fidelity DNA Polymerase (New England Biolabs, www.neb.com). The mutagenizing primers are listed in *SI Appendix*, Table S1 in the supporting information. Sequencing of the mutagenesis products was done at the sequencing service at the Faculty of Chemistry and Biochemistry, Biochemistry I - Receptor biochemistry, Ruhr University Bochum.

### Protein production and purification

The proteins were heterologously produced in *E.coli* BL21 (DE3) Δ*iscR* (48) as described previously with the exception that the sequences coding for the maturases HydE, HydF, and HydG were not co-expressed (49). This proceeding typically results in [FeFe]-hydrogenases that contain all canonical Fe-S clusters, including the [4Fe-4S] sub-cluster ([4Fe]_H_) of the H-cluster, but that lack the diiron site ([2Fe]_H_). In the [FeFe]-hydrogenase field, these enzymes are routinely termed ‘apo’-proteins, and they have to be maturated in vitro (see below). The recombinant proteins were purified by affinity chromatography using Strep-Tactin high-capacity resin (IBA Lifesciences GmbH; www.iba-lifesciences.com/) and employing 0.1 M Tris-HCl (pH 8.0) supplemented with 2 mM sodium dithionite (NaDT) as the basic buffer for all steps. Protein concentrations were determined using the Bradford assay (Bio-Rad; www.bio-rad.com/) (50). The purity of the enzymes was assessed by SDS-PAGE (51) with subsequent Coomassie staining. The purified apo-proteins were aliquoted and stored in gas-tight headspace vessels at −80 °C in 0.1 M Tris-HCl (pH 8.0) supplemented with 2 mM NaDT.

All steps as of induction of expression were performed in an anoxic glove box (Vinyl Anaerobic Chambers; Coy; https://coylab.com) containing a nitrogen gas atmosphere with about 2 % H_2_.

Anaerobic chambers were also employed for all experiments with [FeFe]-hydrogenases unless stated otherwise.

### In vitro maturation

Apo-[FeFe]-hydrogenases were matured in vitro by incubation with a ten-fold molar excess of the chemically synthesized [2Fe]_H_ cofactor mimic ([2FeH[μ-(SCH_2_)_2_NH](CN)_2_(CO)_4_[Et_4_N]_2_) (52-54). The reaction was performed on ice for 1 h in 0.1 M potassium phosphate buffer (pH 6.8) supplemented with 2 mM NaDT. After incubation, the holo-proteins were separated from excess cofactor mimic using NAP-5 columns (GE Healthcare). The purified holo-enzymes were subsequently stored in gas-tight headspace vessels at −80 °C in 0.1M Tris-HCl (pH8.0) containing 2 mM NaDT.

### Hydrogen production assay

Hydrogenase activity assays were performed in 0.1 M potassium phosphate buffer (pH 6.8), containing 100 mM sodium dithionite (NaDT) as the sacrificial electron donor and 10 mM methyl viologen (MV) as the electron mediator. The total reaction volume was 2 mL, containing 400 ng of protein. The reaction mixtures were transferred into glass vials sealed by red rubber Suba seals (Sigma-Aldrich/Merck; www.sigmaaldrich.com) and purged with argon gas for 5 minutes. The vials were then incubated in a shaking water bath at 37 °C for 20 minutes. Afterwards, 400 µL aliquots of the gas phase was injected into a gas chromatography (gas chromatograph GC-2010-Plus (Shimadzu; www.shimadzu.de) equipped with a molsieve column (5 Å; 10 m × 0.32 mm, film thickness 30 µm) and a thermal conductivity detector, using argon as carrier gas)). Quantification of H_2_ was done against a standard curve prepared with 10 % H_2_ in N_2_.

### Assays to test the stability of the [FeFe]-hydrogenases upon long-term aerobic incubation

To assess the long-term aerobic stability of the hydrogenases, protein samples were diluted in 0.1 M Tris-HCl (pH 8.0) buffer without NaDT to a final concentration of 20 mg/ml for incubation at 7°C and to 15 mg/ml for incubation at room temperature. Equal aliquots of the samples were then distributed to 0.2 mL PCR tubes. The tube lids were left open for approximately 30 min to allow complete equilibration with air, after which they were closed. The samples were subsequently incubated in a cold room (approximately 7 °C), and on days 1, 3, 5 and 7, 400 ng of protein was used from the respective tube to determine the hydrogen production activity as outlined above. The same proceeding was employed for testing aerobic stability at room temperature, except that the tubes were incubated for three days at room temperature.

### Assays to test the stability of the enzymes upon 1 h of O_2_ exposure

To test the stability of the hydrogenases upon treatment with pure oxygen gas, protein samples were diluted with 0.1 M Tris-HCl buffer (pH 8.0) without NaDT to a final concentration of 15 μg/mL. About 120 µl of these samples were transferred into 8 mL headspace vessels sealed with red rubber Suba seals (Sigma-Aldrich/Merck) and purged for 1 h with humidified O_2_ gas at a low flow rate to minimize sample volume loss and shear stress. The vials were kept on ice during this proceeding. Afterwards, hydrogen production activity was determined as described above.

### Assays to test hydrogenase stability upon inactivation – reactivation cycles

Protein samples were diluted with 0.1 M Tris-HCl buffer (pH 8.0; without NaDT) to concentrations of 15 mg/ml. The samples were then purged with humidified air at a low flow rate for 15 min, followed by purging with 100% H_2_ at a low flow rate for 20 min. The hydrogenases were kept on ice during the purging steps. Aliquots were collected after each inactivation step, i.e., after air exposure but before H_2_ purging, and assayed using the hydrogen production assay described above.

### Protein film electrochemistry

Cyclic voltammetry and amperometry measurements were performed in an anoxic glove box using a PalmSens potentiostat (PalmSens4, www.palmsens.com/). The three-electrode system consisted of a rotating pyrolytic graphite disk working electrode (3000 rpm), a platinum wire counter electrode, and an Ag/AgCl reference electrode (3 M KCl). The electrochemical cell was equipped with a hydrogen gas inlet and a cooling jacket to maintain the electrolyte temperature at 10 °C.

Protein films were prepared by depositing approximately 3 µL of protein solution (1 mg/mL in 0.1 M Tris-HCl, pH 8.0, with 2 mM NaDT) onto the polished electrode surface. After 3 min of incubation, the electrode was rinsed with ultrapure water. The electrochemical measurements were performed in mixed buffer (pH 7.0) containing 5 mM of each MES, HEPES, sodium acetate, TAPS, and CHES, and 0.1 M NaCl, equilibrated with 100% H_2_. Potentials were converted using E_SHE_=E_Ag/AgCl_ + 0.2174 V. All potentials were referenced to the standard hydrogen electrode (SHE). To prepare O_2_-saturated buffer to be injected for O_2_ stability assays, 0.1 M K_2_HPO4/KH_2_PO_4_ (pH 7.0) was purged with pure O_2_ gas for more than an hour util use.

### ATR-FTIR spectroscopy

Attenuated total reflectance Fourier transform infrared spectroscopy (ATR-FTIR) measurements were performed in an anoxic glove box using a Bruker Tensor II spectrometer (Bruker Optik, www.bruker.com/de) equipped with a BioATR cell II (Harrick; https://harricksci.com/) featuring a double-reflection ZnSe/Si crystal. Approximately 4 µL of protein solution at a concentration of 20-50 mg/mL in 0.1 M Tris-HCl (pH 8.0), was applied to the crystal and the chamber was sealed gas-tight. After the appearance of the amide band, the protein film was gradually dried under a gas atmosphere (N_2_, H_2_, and O_2_). To establish different pH environments during FTIR spectroscopy, proteins were rebuffered to 0.1 M MES (pH 6), 0.1 M HEPES (pH 7), 0.1 M Tris (pH 8), and 0.1 M Tris (pH 9) using NAP5 columns (GE Healthcare).

### Determination of iron and zinc contents of the proteins

Inductively coupled plasma optical emission spectroscopy (ICP-OES) was used to quantify the metal content of the [FeFe]-hydrogenases. A 500 µL solution of 10 µM protein was mixed with an equal volume of 65% HNO_3_ and digested at 100 °C overnight (wet digestion). The samples were then diluted to 5 mL with deionized water and analyzed using an Optima 2100 DV instrument (PerkinElmer Life Sciences, Waltham, MA, USA). Quantification and calibration were carried out using Multielement Standard XVI.

### Cryo-EM Data collection and image processing

To achieve the high protein purity required for cryo-EM, an additional purification step was performed using an ÄKTA Pure™ 25 system operated aerobically. The chromatography column was equilibrated with 1.5 column volumes of 0.1 M Tris-HCl (pH 8.0), and 500 μL of the maturated PbHydA sample, corresponding to approximately 5 mg of protein, was loaded into the sample loop. The column was run at a flow rate of 1 mL/min for a duration equivalent to one column volume, while monitoring UV absorbance at 280 nm. Fractions corresponding to the protein peak were collected and concentrated to 2 mg/mL using Amicon Ultra centrifugal filters (30 kDa cut-off).

For cryo-EM grid preparation, 2–3 μL of the concentrated protein solution was dropped onto glow-discharged grids (R1.2/1.3, Cu, 200 mesh;) using an automated vitrification Vitrobot (Thermo Fisher Scientific) operated at 4 °C and at 100% relative humidity. After a brief incubation period, excess liquid was removed by blotting, and the grids were immediately plunged into liquid ethane for vitrification. The vitrified grids were stored in liquid nitrogen and maintained at –80 °C until imaging.

Cryo-EM data were collected at the CM01 beamline of the European Synchrotron Radiation Facility (ESRF, Grenoble, France) on a Thermo Fisher Scientific Titan Krios transmission electron microscope operated at 300 kV and equipped with a Gatan K3 direct electron detector and a Gatan Quantum LS energy filter. Movies were recorded in super-resolution counting mode (Bin2) at a physical pixel size of 0.84 Å/pixel. Data were collected at a magnification of 105,000 with a defocus range of −0.8 to −2.0 µm in 0.2 µm increments. Each movie consisted of 40 frames, with a total electron dose of 41.1 e⁻/Å². The spherical aberration coefficient was 2.7 mm. A total of 18,498 movies were collected. Following beam-induced motion correction, CFT estimation, and micrograph curation, 15,502 micrographs remained for particle picking. All steps of particle picking, 2D classification, ab-initio reconstruction, 3D refinement, and local CTF refinement were performed in CryoSPARC (55). After automated particle picking, extraction, and 2D classification, 10,494,287 particles were used for ab-initio reconstruction, followed by 3D refinement using 7,783,667 particles. Subsequent processing, including particle re-extraction, a second round of ab initio reconstruction, 3D refinement, local CFT refinement, 3D refinement, further 2D classification, and another round of 3D refinement used 7,366,560 particles. Following the final 2D classification, 6,944,945 particles were subjected to C2 symmetry refinement and reaching an overall resolution of 2.24 Å at the FSC 0.143 criterion.

### Cryo-EM model construction and refinement

The structure of CbA5H in the H_inact_ state (PDB 9F47) (18) was used as the initial model to dock into the cryo-EM density map. Manual building in Coot (56) and real-space refinement in Phenix (57) were performed iteratively to improve the model. The final model was evaluated using standard model validation procedures and was uploaded to the Protein Data Bank under the accession 52CO. Structural figures were generated in PyMOL.

## Additional notes

DeepSeek (www.deepseek), an artificial intelligence tool, was used for language polishing of the first drafts of the manuscript, whereas additional editing rounds were done manually by the authors. The authors are solely responsible for the scientific content and accuracy of the manuscript.

## Data availability

The Cryo-EM structure coordinate and density map of PbHydA in the H_inact_ state have been deposited in the protein data bank under accession numbers 52CO (https://www.rcsb.org/structure/52CO) and 101283. All other data are included in the article and/or supporting information.

## Acknowledgments

J.D. acknowledges funding from the National Key Research and Development Program of China (2022YFA0912000). E.H., A.H. and T.H. received funding from German Research Foundation (Deutsche Forschungsgemeinschaft (DFG)) Research Training Group GRK2341 “Microbial Substrate Conversion (Micon)”. T.H. and U.P.A. are also funded by the DFG under Germany’s Excellence Strategy–EXC 2033–390677874– RESOLV. T.H. additionally acknowledges the funding from VolkswagenStiftung (Az 98621). We acknowledge the European Synchrotron Radiation Facility for provision of beam time on CM01 and BM29. This work used the EM facilities at the Grenoble Instruct-ERIC Center (ISBG; UMS 3518 CNRS CEA-UGA-EMBL) with support from the French Infrastructure for Integrated Structural Biology (FRISBI; ANR-10-INSB-05-02) and GRAL, a project of the University Grenoble Alpes graduate school (Ecoles Universitaires de Recherche) CBH-EUR-GS (ANR-17-EURE-0003) within the Grenoble Partnership for Structural Biology. The IBS Electron Microscope facility is supported by the Auvergne Rhône-Alpes Region, the Fonds Feder, the Fondation pour la Recherche Médicale and GIS-IBiSA. We acknowledge access to compute infrastructure within StrukturaLink Rhein-Ruhr (DFG Grant number 573727698). Mr. Marc Andre Hograindleur is acknowledged for technical assistance in grid preparation for cryo-EM structure determination.

## References

1. Lubitz W & Tumas W (2007) Hydrogen: an overview. Chemical reviews 107(10):3900–3903.

2. Cracknell JA, Vincent KA, & Armstrong FA (2008) Enzymes as working or inspirational electrocatalysts for fuel cells and electrolysis. Chemical reviews 108(7):2439–2461.

3. Jones AK, Sillery E, Albracht SP, & Armstrong FA (2002) Direct comparison of the electrocatalytic oxidation of hydrogen by an enzyme and a platinum catalyst. Chemical communications 38(8):866–867.

4. Tye JW, Hall MB, & Darensbourg MY (2005) Better than platinum? Fuel cells energized by enzymes. Proceedings of the National Academy of Sciences 102(47):16911–16912.

5. Sönmez E, et al. (2025) Reconsidering the Enzyme Kinetics of [FeFe]-Hydrogenases: Improved Turnover Rates and New Insights into pH and Potential Dependence with Eu (II)-Based Solution Assays. Analytical Chemistry 97(48):26393–26403.

6. Stripp ST, et al. (2009) How oxygen attacks [FeFe] hydrogenases from photosynthetic organisms. Proceedings of the National Academy of Sciences 106(41):17331–17336.

7. Swanson KD, et al. (2015) [FeFe]-hydrogenase oxygen inactivation is initiated at the H cluster 2Fe subcluster. J. Am. Chem. Soc. 137(5):1809–1816.

8. Kubas A, et al. (2017) Mechanism of O_2_ diffusion and reduction in FeFe hydrogenases. Nature chemistry 9(1):88–95.

9. Esselborn J, Kertess L, Apfel U-P, Hofmann E, & Happe T (2019) Loss of specific active-site iron atoms in oxygen-exposed [FeFe]-hydrogenase determined by detailed X-ray structure analyses. J. Am. Chem. Soc. 141(44):17721–17728.

10. Peters JW, Lanzilotta WN, Lemon BJ, & Seefeldt LC (1998) X-ray crystal structure of the Fe-only hydrogenase (CpI) from Clostridium pasteurianum to 1.8 angstrom resolution. Science 282(5395):1853–1858.

11. Nicolet Y, Piras C, Legrand P, Hatchikian CE, & Fontecilla-Camps JC (1999) *Desulfovibrio desulfuricans* iron hydrogenase: the structure shows unusual coordination to an active site Fe binuclear center. Structure 7(1):13–23.

12. Birrell JA, Rodriguez-Macia P, Reijerse EJ, Martini MA, & Lubitz WJCCR (2021) The catalytic cycle of [FeFe] hydrogenase: A tale of two sites. 449:214191.

13. Stripp ST, et al. (2022) Second and outer coordination sphere effects in nitrogenase, hydrogenase, formate dehydrogenase, and CO dehydrogenase. Chemical reviews 122(14):11900–11973.

14. Glick BR, Martin WG, & Martin SM (1980) Purification and properties of the periplasmic hydrogenase from *Desulfovibrio desulfuricans*. Can J Microbiol 26(10):1214–1223.

15. Roseboom W, De Lacey AL, Fernandez VM, Hatchikian EC, & Albracht SP (2006) The active site of the [FeFe]-hydrogenase from Desulfovibrio desulfuricans. II. Redox properties, light sensitivity and CO-ligand exchange as observed by infrared spectroscopy. Journal of Biological Inorganic Chemistry 11(1):102–118.

16. Morra S, Arizzi M, Valetti F, & Gilardi G (2016) Oxygen stability in the new [FeFe]-hydrogenase from Clostridium beijerinckii SM10 (CbA5H). Biochemistry 55(42):5897–5900.

17. Winkler M, et al. (2021) A safety cap protects hydrogenase from oxygen attack. Nature communications 12(1):756.

18. Duan J, et al. (2025) Structural determinants of oxygen resistance and Zn^2+^-mediated stability of the [FeFe]-hydrogenase from *Clostridium beijerinckii*. Proc Natl Acad Sci U S A 122(3):e2416233122.

19. Alogaidi A, et al. (2026) Probing the Role of Accessory Domains in Oxygen Stability of [FeFe]-Hydrogenases. J. Am. Chem. Soc.

20. Khundoker R, Majer S, & Silakov A (2026) Redox regulation in O_2_-tolerant [FeFe] hydrogenases: insights from two homologues. Journal of Biological Inorganic Chemistry:1–10.

21. Corrigan PS, Tirsch JL, & Silakov A (2020) Investigation of the unusual ability of the [FeFe] hydrogenase from Clostridium beijerinckii to access an O_2_-protected state. J. Am. Chem. Soc. 142(28):12409–12419.

22. Ghosh S, et al. (2025) Protein Dynamics Affect O_2_-Stability of Group B [FeFe]-Hydrogenase from Thermosediminibacter oceani. J. Am. Chem. Soc. 147(18):15170–15180.

23. Rodriguez-Macia P, et al. (2018) Sulfide Protects [FeFe] Hydrogenases From O_2_. J. Am. Chem. Soc. 140(30):9346–9350.

24. Rodríguez-Maciá P, et al. (2020) Caught in the H_inact_: Crystal Structure and Spectroscopy Reveal a Sulfur Bound to the Active Site of an O2-stable State of [FeFe] Hydrogenase. Angewandte Chemie International Edition 59(38):16786-16794.

25. Felbek C, et al. (2021) Mechanism of hydrogen sulfide-dependent inhibition of FeFe hydrogenase. ACS Catalysis 11(24):15162–15176.

26. Duan J, et al. (2026) Direct Binding of Cysteine-367 Thiolate to the Active Site of the [FeFe]-Hydrogenase from Clostridium beijerinckii in the O_2_-stable State. Biochemistry 65(16):2611–2616.

27. Corrigan PS, Majer SH, & Silakov A (2023) Evidence of atypical structural flexibility of the active site surrounding of an [FeFe] hydrogenase from *Clostridium beijerinkii*. J. Am. Chem. Soc. 145(20):11033–11044.

28. Artz JH, et al. (2020) Tuning Catalytic Bias of Hydrogen Gas Producing Hydrogenases. J. Am. Chem. Soc. 142(3):1227–1235.

29. Fasano A, Jacq-Bailly A, Wozniak J, Fourmond V, & Léger C (2024) Catalytic bias and redox-driven inactivation of the group B FeFe hydrogenase CpIII. ACS Catalysis 14(9):7001–7010.

30. Kisgeropoulos EC, et al. (2025) H-cluster Intermediates and Catalytic Properties of Clostridium pasteurianum [FeFe]-Hydrogenase III. Biochemistry 64(11):2455–2466.

31. Cornish AJ, Gartner K, Yang H, Peters JW, & Hegg EL (2011) Mechanism of proton transfer in [FeFe]-hydrogenase from Clostridium pasteurianum. J. Biol. Chem. 286(44):38341–38347.

32. Duan J, et al. (2018) Crystallographic and spectroscopic assignment of the proton transfer pathway in [FeFe]-hydrogenases. Nature communications 9(1):4726.

33. Duan J, et al. (2026) A histidine-mediated, pendulum-like proton transport mechanism is required for the high catalytic activity of [FeFe]-hydrogenases. J. Am. Chem. Soc. 148(46):50315–50330.

34. Greening C, et al. (2024) Minimal and hybrid hydrogenases are active from archaea. Cell 187(13):3357–3372 e3319.

35. Rutz A, et al. (2023) Increasing the O_2_ resistance of the [FeFe]-hydrogenase CbA5H through enhanced protein flexibility. ACS Catalysis 13(2):856–865.

36. Heghmanns M, et al. (2022) The oxygen-resistant [FeFe]-hydrogenase CbA5H harbors an unknown radical signal. 13(24):7289-7294.

37. Mulder DW, Guo Y, Ratzloff MW, & King PW (2017) Identification of a catalytic iron-hydride at the H-cluster of [FeFe]-hydrogenase. J. Am. Chem. Soc. 139(1):83–86.

38. Reijerse EJ, et al. (2017) Direct observation of an iron-bound terminal hydride in [FeFe]-hydrogenase by nuclear resonance vibrational spectroscopy. J. Am. Chem. Soc. 139(12):4306–4309.

39. Winkler M, et al. (2017) Accumulating the hydride state in the catalytic cycle of [FeFe]-hydrogenases. Nature communications 8(1):16115.

40. Lorent C, et al. (2020) Shedding light on proton and electron dynamics in [FeFe] hydrogenases. J. Am. Chem. Soc. 142(12):5493–5497.

41. Huynh MHV & Meyer TJ (2007) Proton-coupled electron transfer. Chemical reviews 107(11):5004–5064.

42. Lampret O, et al. (2020) The roles of long-range proton-coupled electron transfer in the directionality and efficiency of [FeFe]-hydrogenases. Proc Natl Acad Sci U S A 117(34):20520–20529.

43. Fourmond V, et al. (2026) Direct electrochemistry of hydrogenase, formate dehydrogenase, co dehydrogenase, and nitrogenase: Wiring strategies and mechanistic insights into metalloenzymes that produce solar fuels. Chemical reviews 126(11):6550–6679.

44. Greening C, et al. (2016) Genomic and metagenomic surveys of hydrogenase distribution indicate H2 is a widely utilised energy source for microbial growth and survival. The ISME journal 10(3):761–777.

45. Ji H, et al. (2023) Hydrogenase as the basis for green hydrogen production and utilization. Journal of Energy Chemistry 85:348–362.

46. Peters JW, et al. (2015) [FeFe]-and [NiFe]-hydrogenase diversity, mechanism, and maturation. Biochimica et Biophysica Acta -Molecular Cell Research 1853(6):1350–1369.

47. Søndergaard D, Pedersen CN, & Greening CJSr (2016) HydDB: a web tool for hydrogenase classification and analysis. 6(1):34212.

48. Akhtar MK & Jones PR (2008) Deletion of iscR stimulates recombinant clostridial Fe– Fe hydrogenase activity and H_2_-accumulation in *Escherichia coli* BL21 (DE3). Appl. Microbiol. Biotechnol. 78(5):853–862.

49. Kuchenreuther JM, et al. (2010) High-yield expression of heterologous [FeFe] hydrogenases in *Escherichia coli*. PLoS One 5(11):e15491.

50. Bradford MM (1976) A rapid and sensitive method for the quantitation of microgram quantities of protein utilizing the principle of protein-dye binding. Anal. Biochem. 72(1-2):248–254.

51. Laemmli UK (1970) Cleavage of structural proteins during the assembly of the head of bacteriophage T4. Nature 227(5259):680–685.

52. Li H & Rauchfuss TB (2002) Iron carbonyl sulfides, formaldehyde, and amines condense to give the proposed azadithiolate cofactor of the Fe-only hydrogenases. J. Am. Chem. Soc. 124(5):726–727.

53. Esselborn J, et al. (2013) Spontaneous activation of [FeFe]-hydrogenases by an inorganic [2Fe] active site mimic. Nat. Chem. Biol. 9(10):607–609.

54. Yadav S, et al. (2024) Oxygen sensitivity of [FeFe]-hydrogenase: a comparative study of active site mimics inside vs. outside the enzyme. Physical Chemistry Chemical Physics 26(28):19105–19116.

55. Punjani A, Zhang H, & Fleet DJ (2020) Non-uniform refinement: adaptive regularization improves single-particle cryo-EM reconstruction. Nat. Methods 17(12):1214–1221.

56. Emsley P & Cowtan K (2004) Coot: model-building tools for molecular graphics. Acta Crystallogr D Biol Crystallogr 60 :2126–2132.

57. Afonine PV, et al. (2018) Real-space refinement in PHENIX for cryo-EM and crystallography. Biological Crystallography 74(6):531–544.

