## Supplemental Information for "A persistent protected state results in an [FeFe]-hydrogenase immune to oxygen"

### Supporting Information for
A persistent protected state results in an [FeFe]-hydrogenase immune to oxygen

Feng Zheng[1#], Jifu Duan[1,2#*], Akihiro Kawamoto[3], Anna Maria Wandinger[1], Hok Sau Kwong[4], Julian Kleinhaus[5], Ulf-Peter Apfel[5,6], Silke Leimkühler[7], Eaazhisai Kandiah[4], Eckhard Hofmann[8], Genji Kurisu[3], Anja Hemschemeier[1], Thomas Happe[1*]

[1]Photobiotechnology group, Faculty of Biology and Biotechnology, Ruhr University Bochum, Universitätsstrasse 150, 44801 Bochum, Germany

[2]State Key Laboratory of Engineering Biology for Low-Carbon Manufacturing, In Vitro Synthetic Biology Center, Tianjin Institute of Industrial Biotechnology, Chinese Academy of Sciences, 300308, Tianjin, China

[3]Laboratory for Protein Crystallography, Institute for Protein Research, Osaka University, Suita, Osaka 565-0871, Japan

[4]CM01 beamline, European Synchrotron Radiation Facility (ESRF), Grenoble, France

[5]Activation of Small Molecules/technical Electrochemistry, Faculty of Chemistry and Biochemistry, Ruhr University Bochum, Universitätsstrasse 150, 44801 Bochum, Germany

[6]Department of Power-to-Chemicals, Fraunhofer UMSICHT, 46047 Oberhausen, Germany

[7]Molecular Enzymology, University of Potsdam, 14476 Potsdam, Germany

[8]Protein Crystallography, Faculty of Biology and Biotechnology, Ruhr University Bochum, Universitätsstrasse 150, 44801 Bochum, Germany

#These authors contributed equally to the work.

*Corresponding author: Thomas Happe, Jifu Duan

Email: thomas.happe@rub.de; duanjf@tib.cas.cn

**This PDF file includes:**

Figures S1 to S10
Tables S1 to S2

#### Figures

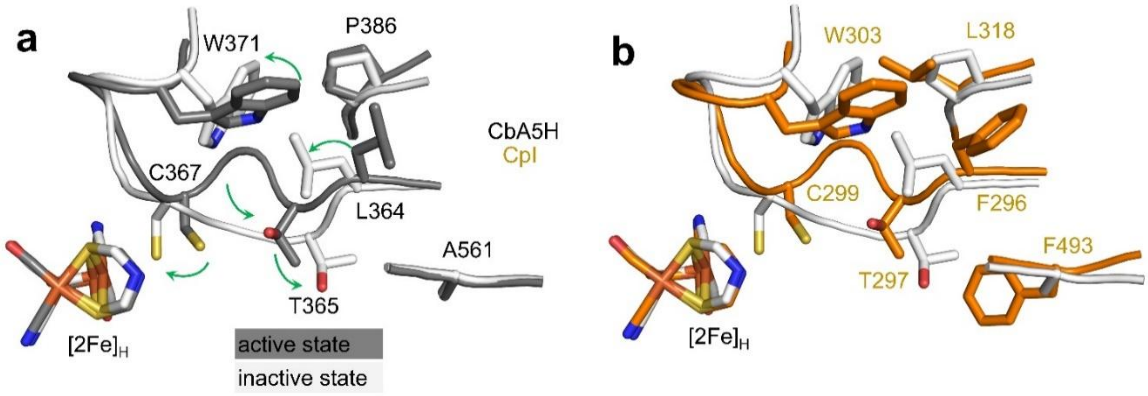

**Fig. S1. Structural features of the $O_2$-protected state adopted by CbA5H. (a)** Comparison of the H-cluster vicinity in structures of CbA5H in the active (PDB 8ZQD, chain A; carbon atoms colored dark gray) (1) and the inactive state adopted upon air exposure (PDB 30JK, chain A; carbon atoms colored white) (2). Green arrows indicate the conformational changes between the active and the $O_2$-protected, but inactive states. **(b)** Overlay of the same protein region of CbA5H in the inactive state as shown in panel **(a)** and of the $O_2$-sensitive [FeFe]-hydrogenase CpI from *Clostridum pasteurianum* (PDB 4XDC, chain A; carbon atoms colored orange) (3).

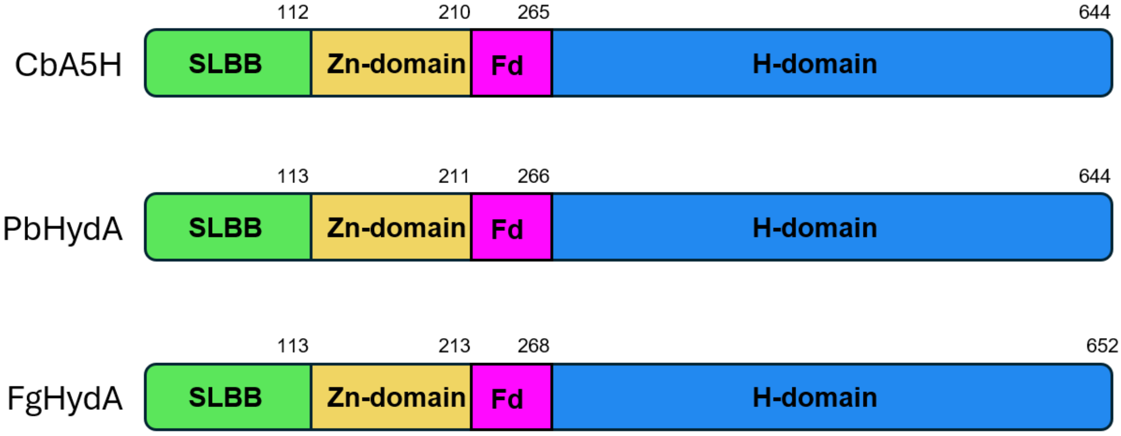

**Fig. S2. Schematic domain architectures of the [FeFe]-hydrogenases CbA5H, PbHydA, and FgHydA.** The protein domains formed by the primary structures of PbHydA, FgHydA and TpHydA are shown relative to the architecture of CbA5H. A full sequence alignment is shown in Figure S3.

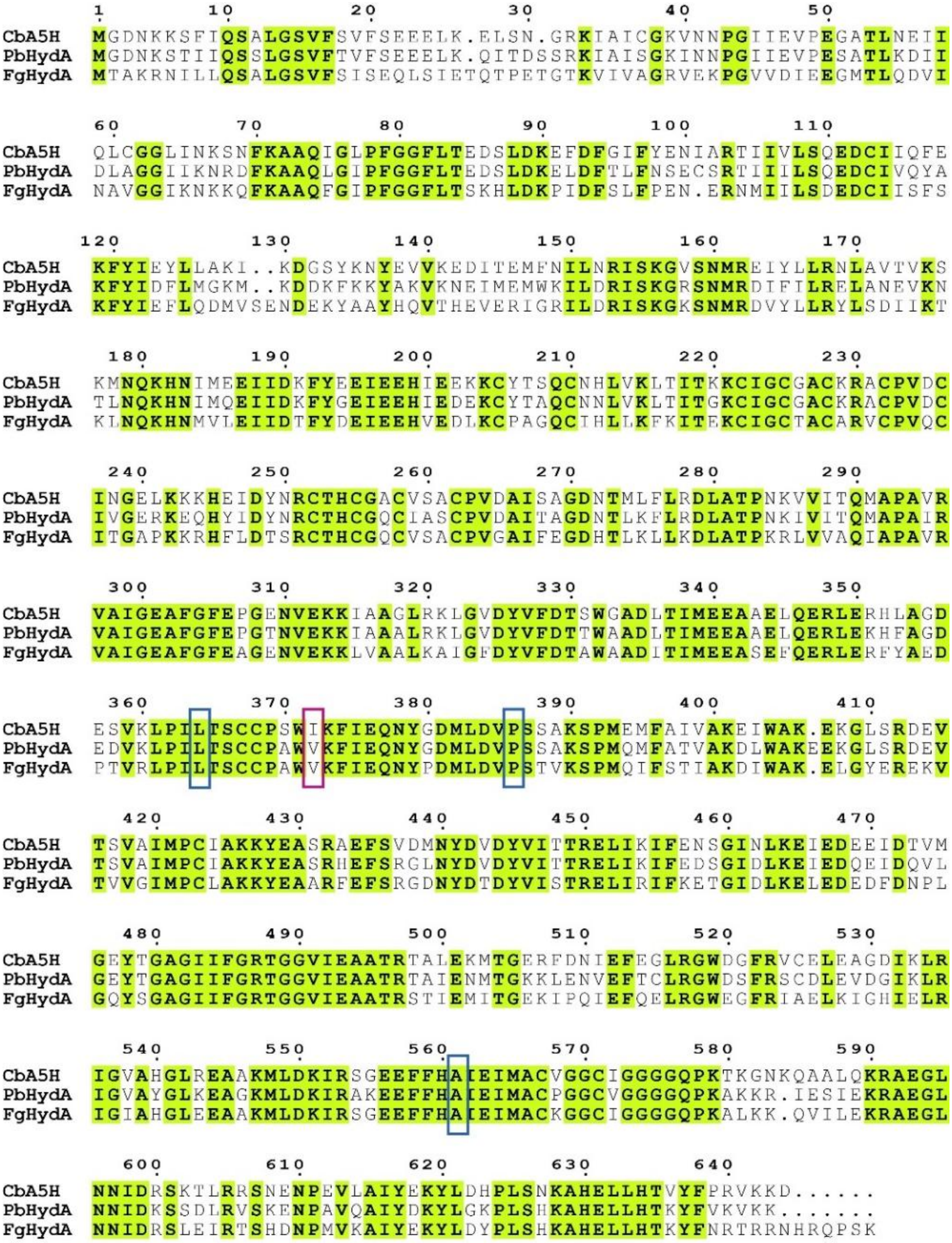

**Fig. S3. Sequence alignment of CbA5H, PbHydA and FgHydA.** Relative to CbA5H, sequence identities of PbHydA, and FgHydA are 76 % and 62 %, respectively. Residues corresponding to the LPA-motif (see introduction in the main text) and CbA5H-I372 are labelled by blue and red frames, respectively

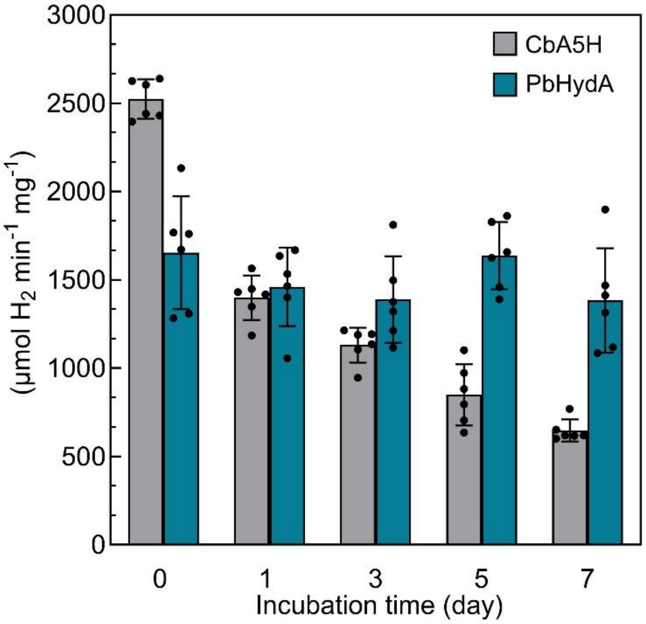

**Fig. S4. Hydrogenase activities of CbA5H and PbHydA after incubation in air at low temperatures.** Proteins at concentrations of 20 mg/mL were incubated in air at 7 °C for seven days. $H_2$ production was assayed after 1, 3, 5, and 7 days as described for Figure 1 in the main text. The residual sodium dithionite concentrations were approximately 1 mM for both CbA5H and PbHydA at the beginning of the experiment.

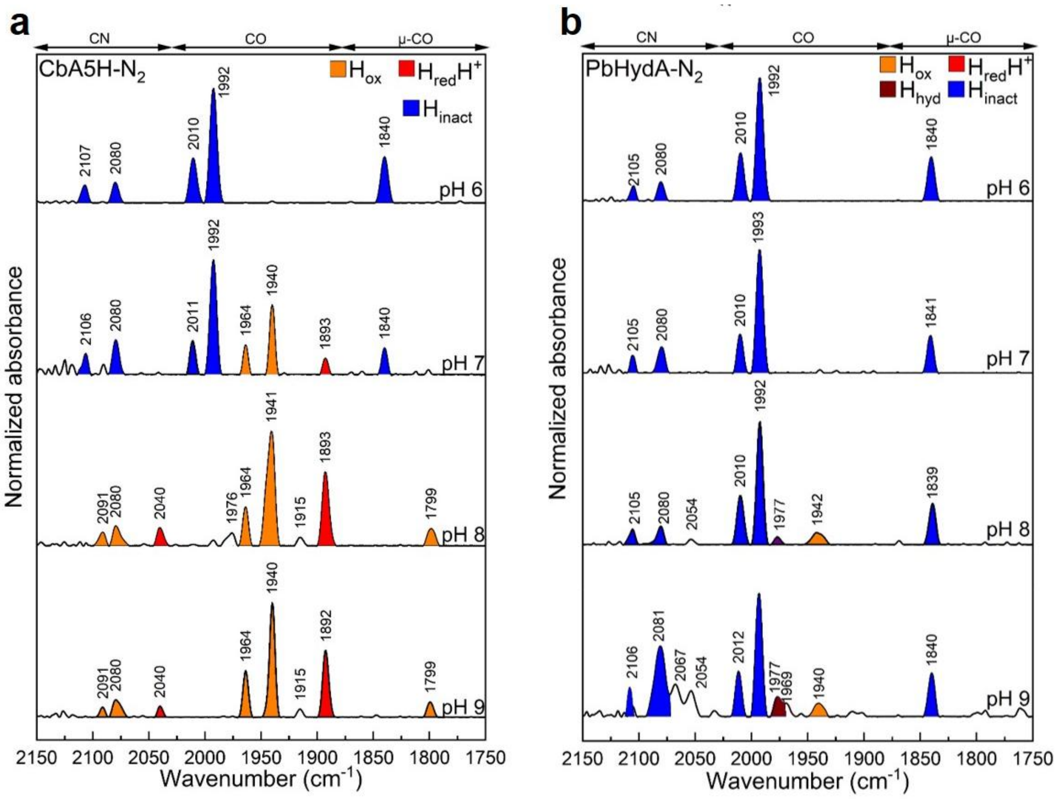

**Fig. S5. ATR-FTIR spectra of CbA5H (a) and PbHydA (b) under an $N_2$ atmosphere at different pH values.** After standard protein preparations, buffer exchange was performed to establish defined pH conditions: 0.1 M MES (pH 6), 0.1 M HEPES (pH 7), 0.1 M Tris (pH 8), and 0.1 M Tris (pH 9). Apart from that, the experimental proceeding was the same as in Figure 2a, b in the main text.

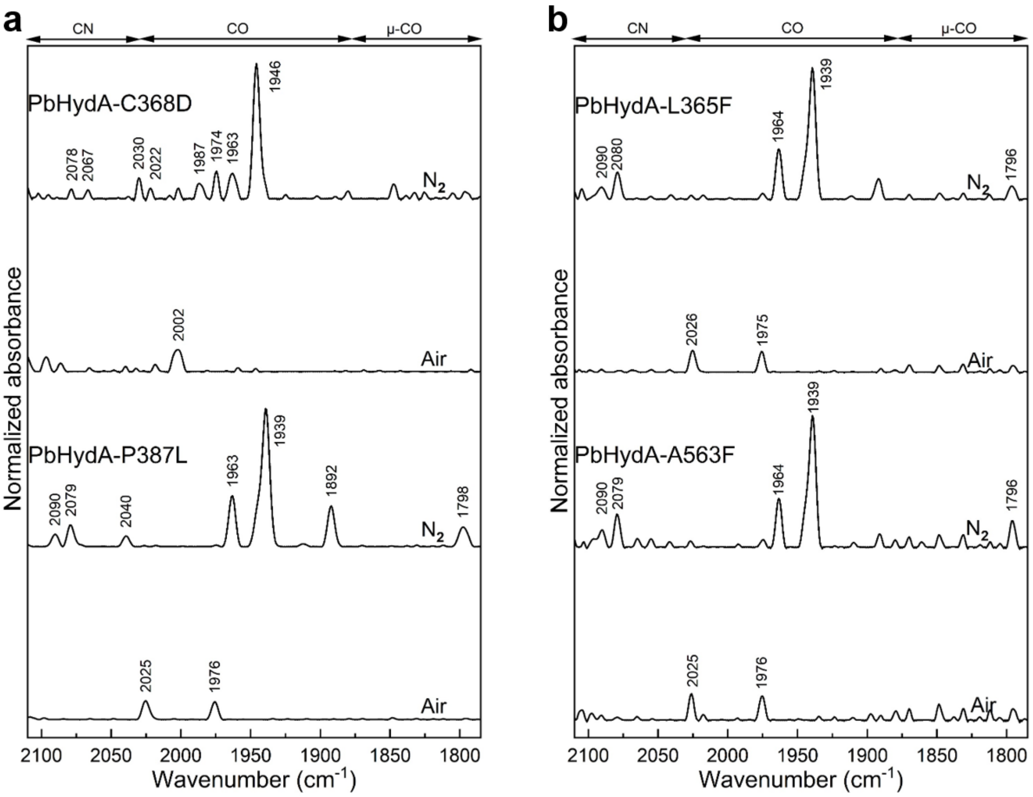

**Fig. S6. ATR-FTIR spectra of PbHydA variants.** Spectra of the enzyme variants C368D, P387L, L365F, and A563F, which had been kept under anoxic conditions, were first recorded under an $N_2$ stream, and then after purging with air for 5-10 min.

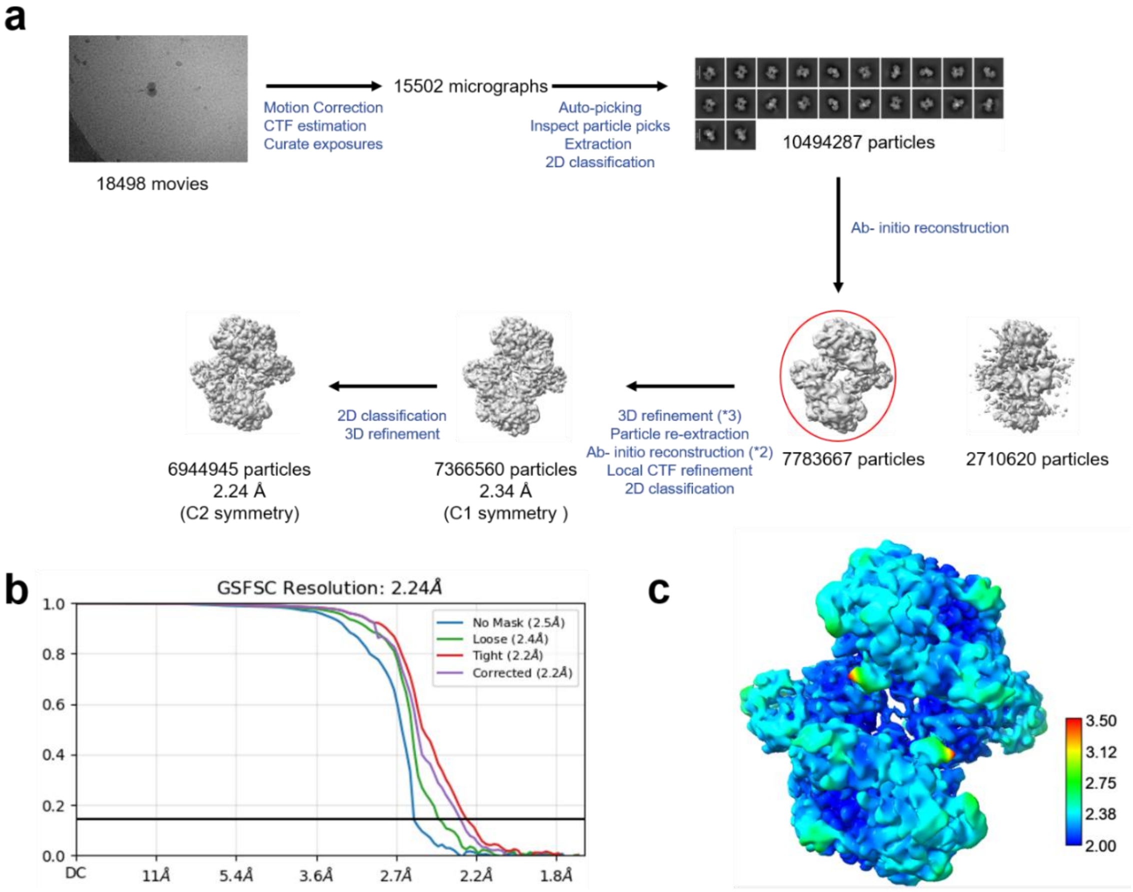

**Fig. S7. Single-particle cryo-EM data processing workflow and resolution validation for PbHydA.** (**a**) Single-particle reconstruction workflow, yielding final 2.24 Å (C2) and 2.34 Å (C1) maps. (**b**) Gold-standard Fourier shell correlation (FSC) curves confirming the 2.24 Å overall resolution. (**c**) Local resolution map of the final density map, colored 2.0–3.5 Å.

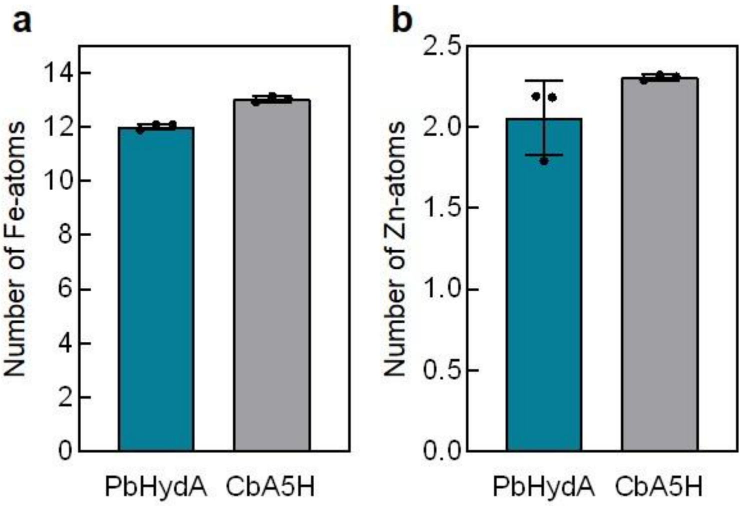

**Fig. S8. Iron and zinc content of PbHydA and CbA5H determined by ICP-OES.** Fe (a) and Zn (b) contents, expressed as the number of metal atoms per protein molecule, were determined by ICP-OES for PbHydA and CbA5H ‘apo’-proteins, i.e. lacking the diiron part of the H-cluster.

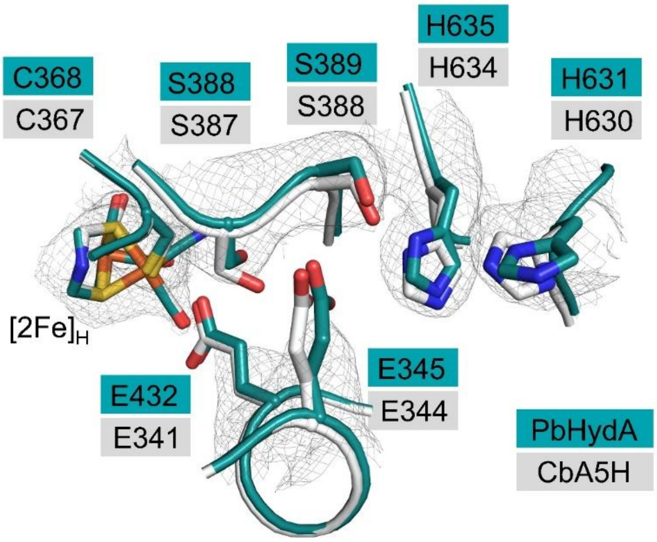

**Fig. S9. Residues of the proton transfer pathway (PTP) are conserved in PbHydA.** The structure of CbA5H in the Hinact state (PDB 30JK) (2) was superimposed onto the structure of PbHydA in the inactive state solved here (PDB 52CO). The electron density map (EMDB 101283) is shown in gray mesh and was contoured at 6 σ for residues of the PTP and for the diiron site of the H-cluster ($[2Fe]_H$) of PbHydA. The two structures are distinguished by coloring the carbon atoms of PbHydA and CbA5H deep teal and white, respectively. The residues of the PTP have been determined for other [FeFe]-hydrogenases before (4-6), and the level of conservation suggests that PbHydA features the same PTP.

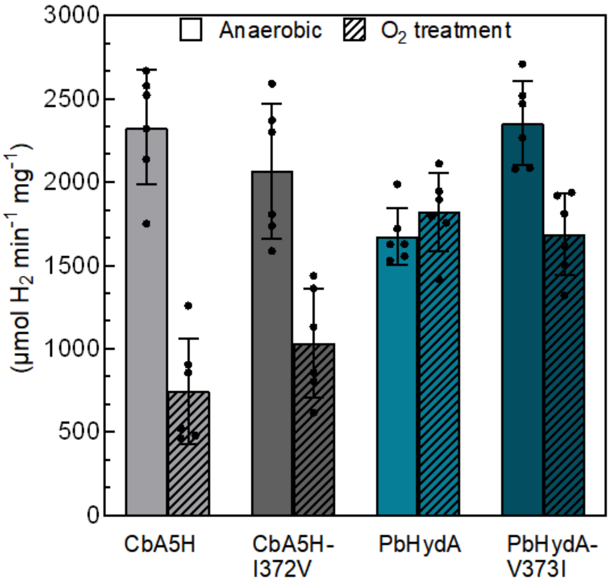

**Fig. S10. Oxygen stability of CbA5H, CbA5H-I372V, PbHydA, and PbHydA-V373I.** Absolute values of $H_2$ production activities of the relative activities shown in Figure 6a of CbA5H, CbA5H-I372V, PbHydA, and PbHydA-V373I under anoxic conditions and after $O_2$-treatment. As for $O_2$ treatment, the proteins at concentrations of 15 μg/mL were treated with humidified pure $O_2$ for 1 h at room temperature. Other experimental conditions are the same as those described in the caption of Figure 6a.

### Tables

**Table S1.** Primers for QuikChange PCR to generate variants of PbHydA and CbA5H.

| | |
|---|---|
| **CbA5H-I372V_for:** | GAGCTGGGTGAAATTCATTGAACAGAACTATGGCG |
| **CbA5H-I372V_rev:** | AATTTCACCCAGCTCGGACAACAGCTG |
| **PbHydA-C368D_for:** | GACCAGTGATTGTCCGGCATGGGTGAAATTCATTG |
| **PbHydA-C368D_rev:** | GGACAATCACTGGTCAGAATCGGCAGTTTCAC |
| **PbHydA-V373I_for:** | GGCATGGATTAAATTCATTGAACAGAATTATGG |
| **PbHydA-V373I_rev:** | CAATGAATTTAATCCATGCCGGACAGCAAC |
| **PbHydA-L365F_for:** | GAAACTGCCGATTTTTACCAGTTGCTGTCC |
| **PbHydA-L365F_rev:** | CTGGTAAAAATCGGCAGTTTCACATCTTCATCG |
| **PbHydA-P387L_for:** | GGATGTTCTGAGTAGCGCAAAAAGTCCGATG |
| **PbHydA-P387L_rev:** | GCGCTACTCAGAACATCCAGCATATCACC |
| **PbHydA-A563F_for:** | GAATTCTTCCATTTTATTGAAATCATGGCATGTCCGGGCGGCTG |
| **PbHydA-A563F_rev:** | CGCAGCCGCCCGGACATGCCATGATTTCAATAAAATGGAAG |

**Table S2.** Cryo-EM structure statistics.

| **PDB ID** | **52CO** |
| --- | --- |
| **Data collection** | |
| Magnification | 105,000 |
| Voltage (kV) | 300 |
| Electron exposure ($e^-/Å^2$) | 41.1 |
| Defocus range (μm) | −0.8 to −2.0 |
| Pixel size (Å) | 0.84 |
| Symmetry imposed | C2 |
| No. of initial particle images | 10,494,287 |
| Final particle images | 6,944,945 |
| Map resolution (Å) | 2.24 |
| FSC threshold | 0.143 |
| Map resolution (Å) | 2.0-3.5 |
| Map sharpening B factor ($Å^2$) | 109.3 |
| **Refinement** | |
| Initial model used | 9F47 (1) |
| **Model composition** | |
| Non-hydrogen atoms | 9476 |
| Protein residues | 1198 |
| Ligands | 10 |
| **Validation** | |
| MolProbity score | 1.66 |
| Clash score | 9.78 |
| Rotamer ourliers (%) | 1.19 |
| **R.m.s deviations** | |
| Bond lengths (Å) | 0.003 |
| Bond angles (°) | 0.595 |
| **Ramachandran plot** | |
| Favored region (%) | 97.55 |
| Allowed region (%) | 2.36 |
| Outliers (%) | 0.08 |

### References

1. Duan J*, et al.* (2025) Structural determinants of oxygen resistance and $Zn^{2+}$-mediated stability of the [FeFe]-hydrogenase from *Clostridium beijerinckii*. *Proc Natl Acad Sci U S A* 122(3):e2416233122.
2. Duan J*, et al.* (2026) Direct Binding of Cysteine-367 Thiolate to the Active Site of the [FeFe]-Hydrogenase from *Clostridium beijerinckii* in the $O_2$-stable State. *Biochemistry* 65(16):2611-2616.
3. Esselborn J*, et al.* (2016) A structural view of synthetic cofactor integration into [FeFe]-hydrogenases. *Chemical Science* 7(2):959-968.
4. Cornish AJ, Gartner K, Yang H, Peters JW, & Hegg EL (2011) Mechanism of proton transfer in [FeFe]-hydrogenase from *Clostridium pasteurianum*. *J. Biol. Chem.* 286(44):38341-38347.
5. Duan J*, et al.* (2018) Crystallographic and spectroscopic assignment of the proton transfer pathway in [FeFe]-hydrogenases. *Nature communications* 9(1):4726.
6. Duan J*, et al.* (2026) A histidine-mediated, pendulum-like proton transport mechanism is required for the high catalytic activity of [FeFe]-hydrogenases. *J. Am. Chem. Soc.* 148(46):50315-50330.
